# P2X7R promotes solid tumor growth and immune evasion through phosphatidylserine externalization and macrophage polarization

**DOI:** 10.64898/2026.12.15.774148

**Authors:** Rachael Pulica, Ahmed Aquib, Varsha Gadiyar, Veronica Kuzdowicz, Mauricio A. Lillo Gallardo, Raymond B. Birge

**Author notes:** Corresponding Authors (RBB) or (RP). **Disclosure of potential conflicts of interest:** RBB is cofounder of a biotechnology company called Targeron Therapeutics, LLC that aims to develop PS-targeting IFNs for immune-oncology applications.

## Abstract

Phosphatidylserine (PS), an anionic phospholipid typically restricted to the inner leaflet of the plasma membrane, becomes externalized on cancer cells in the tumor microenvironment (TME), promoting immune evasion and tumor progression. Previous studies investigating scramblases TMEM16F and Xkr8 on tumor cells implicated both Ca^2+^- and caspase-mediated mechanisms in tumor PS externalization and immunosuppression. Purinergic receptor P2X7 (P2X7R), a non-selective ion channel activated by extracellular ATP, can externalize PS via scramblase Xk. Here, we show that E0771 breast cancer cells externalize PS in the presence of high-concentration extracellular ATP. Knockout (KO) of P2X7R in E0771 cells diminished ATP-mediated PS externalization, while TMEM16F KO did not, suggesting the ATP/P2X7R/Xk mechanism is Ca^2+^-mediated PS externalization-independent. P2X7R KO EO771 and MC38 tumors exhibited reduced growth and metastasis in C57BL/6J mice. This was also seen when EO771 tumors were treated with the P2X7R antagonist AZD9056. Immunodeficient NOD/SCID and Rag1 KO mice showed reduced tumor growth with EO771 P2X7R KO. Strikingly, the tumor-suppressive effect of P2X7R KO was reversed in GM-CSF KO mice, whereby P2X7R KO tumors grew larger than EO771 WT, suggesting that the contribution of tumor cell P2X7R to tumor progression is dependent on host immune context. Single-cell RNA sequencing and flow cytometry on EO771 tumors revealed an M1-like macrophage polarization in P2X7R KO tumors. Moreover, GM-CSF KO mice showed enhanced M2-like macrophage polarization in EO771 P2X7R KO tumors. Together, these results reveal a novel tumor-promoting mechanism where the ATP/P2X7R/Xk pathway externalizes PS on tumor cells and polarizes macrophages towards an immunosuppressive M2-like phenotype.

## Introduction

The eukaryotic plasma membrane is a highly dynamic phospholipid bilayer structure characterized by an asymmetric lipid distribution, which regulates its biochemical and biophysical properties. Under homeostatic conditions, phosphatidylserine (PS), phosphatidylinositol (PI), and phosphatidylethanolamine (PE) are predominantly confined to the inner leaflet, while glycosphingolipids (GSLs), sphingomyelin (SM), and phosphatidylcholine (PC) are localized to the outer leaflet (1). While their charged chemical properties prevent passive transfer across the membrane, cells have adopted dynamic enzymatic protein-assisted transport mechanisms to regulate phospholipid redistribution under both physiological and pathological conditions (2).

Under homeostasis, the asymmetry of anionic phospholipid PS is maintained by ATP-dependent flippases ATP11C and ATP11A. Scramblases such as Xkr8 and TMEM16F are inactive in viable cells. PS is notably externalized during apoptosis, whereby caspases 3 and 7 cleave phospholipid scramblases Xkr4, 8, and 9, and flippases ATP11C and ATP11A, at their caspase recognition sites, leading to irreversible activation or inactivation, respectively (3). This leads to irreversible externalization of PS on the plasma membrane, serving as an “eat-me” signal for phagocytes like tissue-resident and tumor-associated macrophages to engulf apoptotic cells via recognition by PS receptors through a process known as efferocytosis (4).

PS relocalization to the outer surface of the plasma membrane has also been reported under non-apoptotic conditions, both physiologically, such as during platelet activation, cell fusion, T cell activation, and pathologically, including constitutive externalization of PS on solid tumors (5). In the case of PS externalization within the tumor microenvironment (TME), our lab and other laboratories have reported that knockout (KO) of intracellular Ca^2+^-activated scramblase TMEM16F prevents cells from externalizing PS after cytosolic Ca^2+^ levels are raised *in vitro*. Additionally, both TMEM16F and Xkr8 KO tumors in EO771 breast cancer and MC38 colon cancer showed reduced growth, an effect that is lost in immunocompromised mice, implying an immune component contributes to reduced tumor volumes (6, 7). This suggests that PS externalization by both apoptotic and non-apoptotic mechanisms can contribute to host anti-tumor immunity. While scramblases Xkr8 and TMEM16F clearly contribute to tumor growth and, likely, PS externalization in the TME, single KO of TMEM16F or Xkr8 did not fully block tumor growth, suggesting that alternative mechanisms may contribute to the externalization of PS on solid tumors and tumor progression.

The tumor microenvironment of solid cancers contains high levels of extracellular ATP (8). This ATP can be produced and transported from cells via several mechanisms. High levels of glycolysis and oxidative phosphorylation both constantly produce ATP as a byproduct (8–12). Moreover, there are a number of channels that transport ATP to the extracellular space, including Connexin, Pannexin, volume-regulated anion channels, maxi-ion channels, and Ca^2+^ homeostasis modulator 1 channels (9, 13, 14). Tumors additionally have high occurrences of autophagy and necrosis, releasing ATP through extracellular vesicles and cellular rupture, respectively (9, 15–17). Extracellular ATP in the TME contributes to many protumoral processes, including metastasis, proliferation, and migration (18). Elevated ATP can also drive immune suppression through its breakdown into immunosuppressive adenosine via CD39 and CD73 (19). Extracellular adenosine can then bind adenosine receptors such as A2A on immune cells, promoting increased T regulatory cell differentiation, decreased antigen cross-presentation, increased M2 macrophage polarization and VEGF production, and decreased NK cell activity (20). Alternatively, ATP is also known to promote inflammation in some cases by activating the inflammasome via Caspase-1 and Gasdermin D, presenting it as both a pro- and anti-tumoral nucleotide (21).

The purinergic receptor P2X7 (P2X7R) is a homotrimer present on the cell membrane and serves as an ATP-gated channel and non-selective pore. Upon binding extracellular ATP, P2X7R forms a channel or pore that can transport Ca^2+^ and Na^2+^ into the cytosol and K^+^ out, as well as non-selectively transporting molecules up to 900 Da (22, 23). P2X7R is highly expressed in immune cells of myeloid and lymphoid origin, as well as microglia, although lower levels are detected broadly across epithelial, endothelial, and mesenchymal cell types. Overexpression of P2X7R has been associated with many cancer types, including colorectal, breast, and lung cancers (23–29). Clinically, high levels of P2X7R expression are positively correlated with aggressive tumor pathology and worse overall survival (26). Additionally, P2X7R has been shown to stimulate MMP-2 release, upregulation of TGFβ, and phosphorylation of Smad-2/3, promoting tumor metastasis, invasion, and fibrosis (29, 30).

In addition to the post-receptor signaling function of P2X7R, studies also indicate that, when bound by ATP, P2X7R externalizes PS through the scramblase Xk (31–33), a paralog to the XKR family that functions with lipid transfer protein Vps13a to bidirectionally transfer PS. Interestingly, although P2X7R transports Ca^2+^ into the cell, P2X7R-induced PS externalization has been shown to be TMEM16F- and Ca^2+^-independent in thymocytes and T cells, and, conversely, the Ca^2+^/TMEM16F-mediated PS externalization is shown to be P2X7R- and ATP-independent (31, 34). However, the relationship between P2X7R/Xk/ and TMEM16F/Ca^2+^ has not yet been validated in pathological conditions. Given the pro-tumoral role of PS externalization and tumor immune evasion in our previous studies, we investigated the effects of loss of P2X7R on solid tumor PS externalization and tumor growth in E0771 orthotopic and MC38 subcutaneous murine tumor models. We show that P2X7R is highly expressed in both EO771 breast cancer and MC38 colon cancer cell lines, and when P2X7R or Xk is deleted in EO771 cells, they lose their ability to externalize PS when treated with ATP. In both the E0771 and MC38 models, P2X7R KO tumors yielded reduced tumor growth *in vivo* and a pro-inflammatory M1-like macrophage polarization, resulting in a more inflammatory tumor, independent of T, B, and NK cells. Overall, these data reveal a mechanism whereby the P2X7R/ATP/Xk axis promotes PS externalization in the TME, resulting in anti-inflammatory immune polarization.

## Materials and Methods

### CELL CULTURE

EO771, MC38, and B16-F10 cells were grown in DMEM, 10% FBS, 1% penicillin/streptomycin. Murine intestinal epithelial (mIECs) and 4T1 cells were grown in RPMI, 10% FBS, 1% penicillin/streptomycin. MC38, B16-F10, and 4T1 cells were supplemented with 2mM L-glutamine added. Nominally Ca^2+^-free DMEM was purchased from Gibco (21068028) and supplemented with 10% FBS and 1% penicillin/streptomycin. Cells were maintained in a humidified incubator at 37°C and 5% CO_2_.

### ANNEXIN V ASSAYS

#### Flow cytometry

Cells were treated with 1mM ATP for 16, 18, 20, and 24 hours or 500 µM ATP for 24 hours. Cells were then stained in Annexin V binding buffer (10 mM HEPES, 150 mM NaCl, and 2.5 mM CaCl2) with Annexin V and 7-AAD (live/dead stain) (BD #BDB556422, Biolegend #50-169-259), and incubated in the dark for 30 minutes at 4°C. After staining, they were resuspended in Annexin V binding buffer for analysis using a BD LSR II or BD LSRFortessa X-20 flow cytometer.

#### Dual reporter assay

Cells were seeded in a white 96-well plate. After 18, 20, 22, and 24 hours of 1mM ATP treatment, luminescence (Annexin V) and GFP (necrosis) were quantified using the Promega RealTime-Glo Annexin V Apoptosis and Necrosis Assay kit (JA1011). Measurements were normalized to untreated cells and media-only wells.

### PROTEIN PURIFICATION

Plasmids were purified using the QIAGEN Plasmid Maxi Prep Kit (#12162). Expi293F cells were cultured in Erlenmeyer flasks and split to a confluency of 1 x 10^6^ cell per mL media. Cells were transfected with the given plasmids using an ExpiFectamine 293 Transfection Kit (ThermoFisher, A14525). 18 hours following transfection, enhancers provided in the kit were added to the cultures at 250 µL enhancer A and 2.5 mL enhancer B per 50 mL media. 72 hours following this, the cultures were centrifuged, and the supernatant was collected and filtered through a 0.45 µm filter. Both sodium azide and PMSF were added to the filtered supernatant, as well as 1 mL of TALON metal affinity resin (TaKaRa, 635502) per 50 mL of total volume. This supernatant/bead solution was incubated on an end-to-end rocker at 4°C for 48 hours. Upon completion of the incubation time, the supernatant was passed through a protein purification column, allowing the beads to aggregate at the bottom of the column. The column was then washed with 5 mL 1x phosphate buffer (GOLDBIO, P-500-50). The final purified protein was eluted in 5 mL of 200mM imidazole (diluted in 1x phosphate buffer). The proteins were concentrated and dialyzed in PBS using protein concentrators with a 10 kDa cutoff. Protein concentration was assessed using Nanodrop and Bradford assay. Coomassie-stained gels were used to assess protein purity. Western blots were also performed for Myc-tag and Annexin V (Annexin V-mVenus) (data not shown). Proper binding capabilities to externalized PS were assessed using either 6x-His-tag-based flow cytometry or fluorescent microplate assay (data not shown).

### *IN VIVO* IMAGING STUDIES

IVIS Spectrum 2 imaging was used to assess PS externalization *in vivo* on EO771 WT and P2X7R KO tumors. For this experiment, female C57BL/6J mice were implanted with EO771 WT or P2X7R KO tumors. On day 27, mice were injected intraperitoneally with 40 µg of purified Annexin V-mVenus. 48 hours later, they were imaged for GFP using an IVIS Spectrum 2.

### QUANTITATIVE REAL TIME PCR

RNA was collected using an RNeasy Mini Kit (QIAGEN, 74104) and quantified using Nanodrop spectrophotometer. cDNA was generated using Multiscribe reverse transcriptase (Applied Biosciences, 7368814). qPCR was performed using SYBR Green master mix (Bio-Rad, 1725121). Expression (ΔΔCT) was calculated using β-Actin as a housekeeping gene (Supp Table 1).

### FLUO-4 AM CALCIUM IMAGING

This protocol was adapted from that of Dr. Mauricio Lillo Gallardo’s lab (35). 12 mm coverslips were soaked in 100% ethanol and allowed to dry. 0.2% gelatin diluted in water was added to each coverslip and pipetted off. The coverslips were then adhered to a 35 mm plate using Vaseline. 1×10^4^ EO771 WT or P2X7R KO cells were resuspended in DMEM 10% FBS, pipetted onto each coverslip, and incubated overnight. Once cells were visibly adhered, coverslips were washed with PBS, and the entire 35 mm plate was resuspended in DMEM 10% FBS until staining. When it was time to stain, each coverslip was transferred to its own 35 mm plate. For each plate, Fluo-4 AM was diluted to 2 µM in 2 mL of 1x MOPS-Tyrode buffer (5mM MOPS, 118mM NaCl, 5.4mM KCl, 2.5mM CaCl2, 1.2mM KH2PO4, 1.2mM MgSO4, 23.8mM NaHCO3, 11.1mM Glucose) and was added to the plate. Cells were stained for 30 minutes in the dark at room temperature. They were then imaged using a water-immersion confocal microscope at 40x in the GFP channel every 3 seconds for 3 minutes. At the 30-second mark, 100 µM ATP was added in 1 mL of 1x MOPS-Tyrode buffer, bringing the concentration to 33.33 µM ATP. Imaging continued until the 3-minute mark.

### INCUCYTE-BASED CALCIUM QUANTIFICATION

Incucyte live imaging was used to measure cytosolic Ca^2+^ using Fluo-4 AM (Fluo-4). EO771 WT and P2X7R KO cells were seeded at 4×10^3^ cells in a 96-well plate. The following day, they were stained with 1 µM Fluo-4 for 30 minutes at 37°C. An extra row of cells was left unstained as a negative control. Following the incubation period, cells were washed with DMEM and resuspended in either regular DMEM 10% FBS or DMEM 10% FBS with 1mM ATP. The plate was loaded into the Incucyte, and scans of green fluorescence were taken every 15 minutes for 3 hours.

### KNOCKOUT OF P2X7R AND XK

P2X7R was knocked out of EO771 and MC38 cell lines, and Xk was knocked out of EO771 cells using gRNA designed through Synthego (P2X7R) and IDT (Xk). The gRNA was transfected with GenCrispr NLS-Cas9-EGFP Nuclease (Genscript, Z03393-50) using the Lipofectamine CRISPRMAX Cas9 Transfection Reagent (ThermoFisher, CMAX00001). 24 hours following transfection, GFP-positive single-cell clones were FACS sorted using a BD FACSAria Fusion flow cytometer. Validation was performed using Western blot and qPCR.

P2X7R gRNA: CGCUCACCAAAGCAAAGCUG

Xk gRNA 1: GAACACGGACGCUAUCACCGGUUUUAGAGCUAGAAAUAGCAAGUUAAAAUAAGGCUAGUCCGUUAUCAACUUGAAAAAGUGGCACCGAGUCGGUGCUUUU

Xk gRNA 2: GGCUAAGAUGUUGCAACGUAGUUUUAGAGCUAGAAAUAGCAAGUUAAAAUAAGGCUAGUCCGUUAUCAACUUGAAAAAGUGGCACCGAGUCGGUGCUUUU

### WESTERN BLOT

Cells were lysed using HNTG lysis buffer. Lysates were incubated on ice for 30 minutes, then centrifuged at 14,000 RPM for 20 minutes. Protein quantification was performed using a Bradford assay. Final samples were prepared by combining lysate with 6x loading buffer with β-Mercaptoethanol and boiling for 5 minutes. Polyacrylamide gels used were composed of a 10% resolving SDS gel (1.5M Tris, pH 8.8) and a 4% stacking SDS gel (0.5M Tris, pH 6.8). Following electrophoresis, proteins were transferred onto a PVDF membrane and blocked in 5% non-fat dried milk diluted in 1x TBS. Primary antibodies were diluted 1:1000 or 1:500 in 1x TBS, and membranes were incubated in the primary antibody dilutions overnight at 4°C. The membranes were incubated in secondary antibody diluted 1:4,000 or 1:10,000 (β-Actin) for 1 hour at room temperature. They were developed using ECL and imaged using a Bio-Rad ChemiDoc Imaging System. Protein concentrations were normalized to β-Actin. Antibodies used were β-Actin (Cell Signaling, #3700), P2X7 Receptor (alomone labs, #APR-004), and Xk (proteintech, #12830-1-AP).

### MERTK REPORTER ASSAY

For this assay, a MerTK receptor reporter cell line was used, wherein the MerTK receptor is fused to the transmembrane and signaling domains of interferon gamma, allowing for MerTK binding and activation to produce a phosphorylated STAT1 (pSTAT1) output (36). EO771 WT or MerTK reporter cells were plated in a 6 well plate at 0.4×10^6^ cells per well. The cells were treated with either 300 µM BzATP for 5 minutes, or 1, 0.5, or 0.25 mM ATP for 20 hours. After the treatment duration, these cells were trypsinized, counted, and 225,000 cells were independently incubated with the reporter cells for 30 minutes at 37°C. These wells were then washed with PBS, lysed, and pSTAT1 signal was quantified using Western blot. Untreated EO771 cells, as well as a well of reporter cells only, were used as negative controls.

### CLEAVED CASPASE-3 INTRACELLULAR FLOW CYTOMETRY

EO771 WT or P2X7R KO cells were seeded in a 6-well plate. The following day, the cells were either left untreated in DMEM 10% FBS or treated with 1mM ATP in DMEM 10% FBS for 18 hours. After the treatment was complete, the cells were centrifuged and resuspended in Fc block (Fc receptor binding inhibitor) (diluted 1:50). After a 5-minute incubation on ice, flow cytometry buffer with Zombie UV (live/dead) was added to the cells, and they were incubated for 20 minutes in the dark on ice. The cells were then washed, resuspended in 1x BD Cytofix/Cytoperm solution (BD, 554714), and incubated for 20 minutes on ice. They were washed with Perm/Wash Buffer (BD, 554714) diluted in water to 1x solution. Cleaved caspase-3 antibody was then added to the cells in 50 µL 1x Cytofix/Cytoperm buffer. The cells were incubated 30 minutes on ice in the dark. They were washed with 1x Perm/Wash buffer, resuspended in flow staining buffer, and analyzed using a BD LSRFortessa X-20.

### PROLIFERATION ASSAY

4×10^3^ cells were seeded in a 96-well plate. The following day, Incucyte was used to measure brightfield images for confluency every 3 hours for 69 hours.

### TUMORSPHERE ASSAY

In a flat 96-well plate, 1×10^3^ cells were seeded in a 50:50 mixture of DMEM and Matrigel at 37°C. Incucyte took spheroid scans every 3 hours for 69 hours.

### MTT ASSAY

4×10^3^ cells were seeded in a 96-well plate. They were either treated the next day with 1 mM ATP for 24 hours or left untreated. After this, media was replaced with 50% MTT solution 50% DMEM for 3 hours at 37°C. DMSO was added to each well, and the plate was incubated in the dark at room temperature for 15 minutes. Readings were then taken at OD=590 and normalized to a media-only control.

### ADHESION ASSAY

Cells were seeded at a density of 1×10^4^ in a 96-well plate in either DMEM 10% FBS or DMEM 10% FBS 1mM ATP for 2 or 24 hours. After incubation, they were washed and stained with 0.1% crystal violet for 20 minutes. The crystal violet was washed out, and cells were fixed with methanol at room temperature for 20 minutes. The plate was read at OD=570 nm. Readings were normalized to media-only control wells.

### ANIMAL STUDIES

All mouse experiments were performed in accordance with the guidelines and under the approval of the Institutional Animal Care and Use Committee at Rutgers University, Rutgers New Jersey Medical School (Newark, NJ). All mice used were housed in a pathogen-free facility at Rutgers University Cancer Center. These mice were maintained under a 12-hour light cycle, fed Picolab Rodent Diet 20 (LabDiet, 5053), and provided with Hydropacs that were changed as needed. Mice were either bred in-house or purchased from Jackson Laboratories. Strains used: C57BL/6J (000664), NOD/SCID (005557, NOD.Cg-Prkdcscid Il2rgtm1Wjl/SzJ), GM-CSF KO (026812, B6.129S-Csf2tm1Mlg/J), and Rag1 KO (002216, B6.129S7-Rag1tm1Mom/J).

### TUMOR IMPLANTS

0.5×10^6^ tumor cells (EO771 or MC38) per mouse were suspended in 50 µL of serum-free, filtered DMEM. Prior to injection, the cell solution was mixed in a 1:1 ratio with Matrigel. 8–12-week-old female C57BL/6J, NOD/SCID, GM-CSF KO, or Rag1 KO, or male C57BL/6J mice were anesthetized with 100mg/kg ketamine/xylazine. Following anesthesia, hair was removed from the injection site using Nair (left mammary fat pad for females (EO771), right flank for males (MC38)). 100 µL of the cell/Matrigel solution was injected into the required tumor implant area.

Tumor volumes were measured with calipers every 2-3 days until endpoint (day 28, 29, or 31). At the endpoint, mice were euthanized, and tumors were weighed. Lungs were preserved in Bouin’s solution to count metastases. Tumors were either processed for flow cytometry or fixed in Conc. Fix & Perm Buffer B (10x Genomics, 2001301) for single-cell sequencing.

### TUMOR FLOW CYTOMETRY

To prepare tumors for flow cytometry, they were diced into small pieces and incubated in RPMI, 1mg/mL collagenase I, 1mg/mL collagenase IV on a rocker at 37°C for 30 minutes. The tissue was then filtered through a 70 µm strainer and resuspended in RPMI 10% FBS and RPMI no FBS (2:1 ratio). Cells were centrifuged at 1500 RPM for 5 minutes, resuspended in ACK lysis buffer, and incubated on ice for 5 minutes. The solution was neutralized with RPMI 10% FBS, filtered through a 40 µm strainer, and centrifuged. Cells were resuspended in flow cytometry buffer (PBS 3% FBS).

1×10^6^ cells were used per sample in a U- or v-bottom 96-well plate. An extra sample was kept as an unstained control, and another was boiled as a positive control for Zombie UV live/dead stain. The samples were suspended in Fc block for 10 minutes. The antibody master mix was then added to each sample in an equivalent volume as the Fc block in flow cytometry buffer. Antibodies in this mix included CD45, CD3, Ly6G, CD11C, F4/80, CD206, TGFβ, and CD74. The cells were incubated in the dark for 30 minutes at 4°C. They were then washed with PBS and resuspended in Zombie UV viability dye. The plate was incubated for 30 minutes at 4°C, then washed with PBS. The samples were fixed in 4% paraformaldehyde for 20 minutes on ice, washed with flow cytometry buffer, and resuspended in flow cytometry buffer for analysis. The samples were analyzed on a BD LSRFortessa X-20.

### P2X7R ANTAGONIST TREATMENTS

Female C57BL6/J mice were implanted with EO771 WT tumors (0.5 x 10^6^ cells/tumor) according to the previously listed protocol. Tumors were allowed to grow until day 8. P2X7R antagonist AZD9056 hydrochloride (MedChemExpress, HY-19427A) was diluted to 50 µg/µL in DMSO. On days 8, 11, 13, 15, 18, and 25, mice were either treated with 12.5 mg/kg AZD9056 or DMSO diluted in PBS vehicle control. Tumors were measured every 2-3 days, and mice were weighed each time to assess the needed dose for their next treatment. On day 28, mice were euthanized, and tumors were measured and weighed.

### SINGLE-CELL RNA SEQUENCING

Single-cell RNA sequencing was performed with Admera Health using 10x Genomics GEM-X Flex v2. 0.5×10^6^ EO771 WT or P2X7R KO cells were implanted into the mammary fat pad of 8–10-week-old female C57BL/6J mice according to the protocol above. On day 29, the mice were euthanized, tumors were extracted, and 25-35 mg of tumor was set aside. This piece of tissue was diced finely on ice. 10x Genomics Fixation Buffer B was added to the tissue, which was then incubated at 4°C for 16-24 hours. After the incubation was complete, the sample was centrifuged at 850 RCF for 5 minutes at 4°C. The pellet was washed and resuspended in 10x Genomics Quenching Buffer B. 10x Genomics Enhancer was added. 50% glycerol was added to obtain a final stock concentration of 10%. The samples were stored at -80°C until submission to Admera Health. One tumor was used per genotype.

Once the data was collected and the Fastq files were returned, FastQC was run in order to assess their initial quality. The samples were then run through cellranger multi (10x Genomics Cell Ranger v10.1.0) to demultiplex and align the sequences (37). Analysis was performed using R-4.5.1. Packages Seurat and ggplot2 were used to perform further quality control, calculate mitochondrial percentage, normalize counts, scale data, run principal component analysis (PCA), cluster cells, and run UMAP (38, 39). Seurat, SingleR, and celldex were then used to read in ImmGen Data as a reference for cell annotation and gene expression (38, 40, 41).

The single-cell RNA sequencing data and code generated in this study are publicly available on Code Ocean in the capsule EO771_P2X7R KO_2026_Pulica_Birge at DOI: 10.24433/CO.0705009.v1.

### SOFTWARE, STATISTICS, AND GRAPHING

All graphs were generated using GraphPad Prism 10. Statistical analysis was performed using GraphPad Prism 10 and R 4.5.1. Flow cytometry data was analyzed with FlowJo_v10.8.1. IVIS data was quantified with Living Image software. Western blot bands and fluorescent imaging were quantified using ImageJ. The model in Figure 7 was created with Biorender.

When a statistical test was selected to compare more than 2 groups, the groups must have been either all approximately normal (Shapiro-Wilk p>0.05), or if n≥30, then the groups must have been the same size. If this normality assumption was met, a Levene’s test was run (unless n≥30, then this step could be skipped) to confirm approximately equal variance with p>0.05. If this test failed, then a Welch’s F test was used. If this assumption was met, a one-way ANOVA was run, with Bonferroni correction applied to any follow-up independent-samples t-tests. When comparing two independent groups, a Shapiro-Wilk test for approximate normality was run. If p<0.05, then a 2-sample Wilcoxon Test was used. If p≥0.05, then Levene’s test for approximately equal variance was run. If p<0.05, then a Welch’s t-test was used. If p≥0.05, an independent-samples t-test was used. For the correlation statistic, Pearson’s r correlation coefficient was calculated. For the tumor studies, overall differences were calculated with a factorial ANOVA. Follow-up post-hoc testing followed this to compare the groups on each day using independent-samples t-tests.

## Results

### Extracellular ATP externalizes PS on EO771 breast cancer cells

When P2X7R expression levels were interrogated in multiple cell lines, EO771 luminal B breast cancer showed significantly higher receptor expression than other cell lines followed by MC38 colon cancer and B16-F10 melanoma cells (Fig 1A). 4T1 triple-negative breast cancer and MIEC cells (murine intestinal epithelial cells; non-cancer control) had very little P2X7R expression (Fig 1A). P2X7R was also significantly more highly expressed compared to other P2X receptors (Fig 1B) or P2Y receptors (Fig 1C) in EO771 cells, suggesting that any purinergic signaling in this cell line is most likely due to P2X7R. Gene expression data from the gene-chip data in the TNM database showed that primary tumor breast tissue had significantly higher P2X7R expression than normal breast tissue in human patients, indicating that P2X7R is playing a pro-tumoral role in breast cancer in real-world patients (Fig 1D) (42).

**Figure 1.**
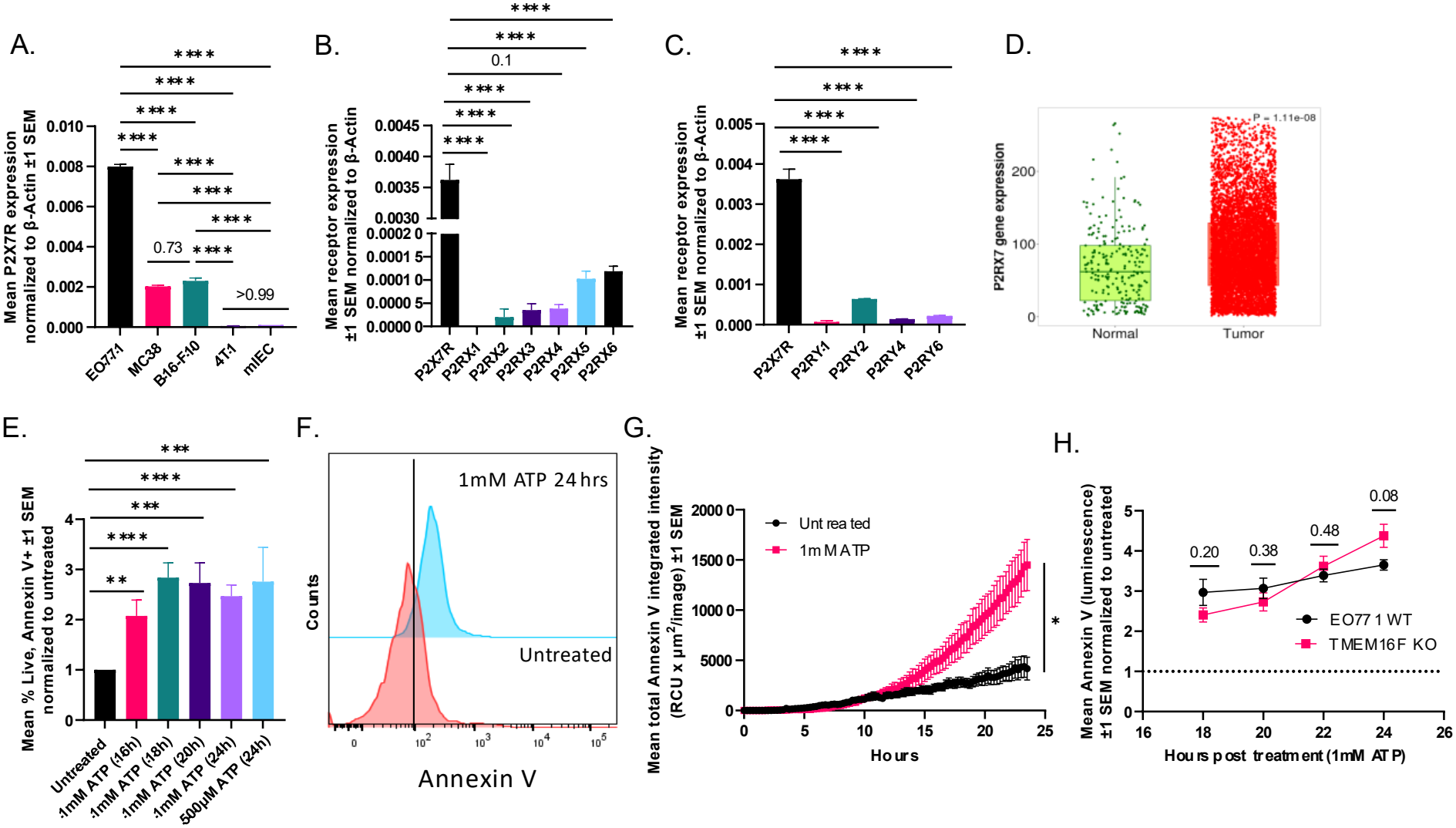
EO771 cells upregulated P2X7R and externalized PS following ATP treatment. P2X7R expression of EO771, MC38, 4T1, B16-F10, and mIEC was assessed using qPCR. Gene expression was normalized to β-Actin (independent-samples t-test, p<0.0001, two-tailed, n=3) (A). QPCR was used to determine the expression of the P2X (independent-samples t-test, p<0.0001 (P2RX1, P2RX2, P2RX3, P2RX5, P2RX6), two-tailed; two-sample Wilcoxon Test, p=0.10 (P2RX4), n=3) (B) and P2Y receptors (independent-samples t-test, p<0.0001, two-tailed, n=3) (C) in EO771 cells. Patient normal versus tumor breast tissue P2X7R expression was compared using the TNM database chip-seq data (Mann-Whitney U test, p<0.0001) (D). EO771 cells were treated with 1mM ATP for 16, 18, 20, and 24 hours, and 500 µM ATP for 24 hours. PS externalization was assessed using Annexin V flow cytometry (independent-samples t-test, p<0.01 (16 hours, n=5), p<0.0001 (18 and 24 hours, n=5,6), p<0.001 (20 hours, n=7), two-tailed), (two-sample Wilcoxon Test, p<0.001 (500 µM, 24 hours, n=7)) (E,F). Incucyte was used to measure Annexin V signal every hour for 24 hours on EO771 cells either left untreated or treated with 1mM ATP (independent-samples t-test, p<0.05, two-tailed, n=3) (G). EO771 WT and TMEM16F KO cells were treated with 1mM ATP, and a dual reporter assay was used to assess Annexin V after 18, 20, 22, and 24 hours (independent-samples t-test, p=0.2 (18 hours), p=0.38 (20 hours), p=0.48 (22 hours), p=0.08 (24 hours), two-tailed, n=3) (H). Data points reflect mean ±1 SEM. *=p<0.05, **=p<0.01, ***=p<0.001, ****=p<0.0001.

EO771 cells were treated with high-concentration ATP or left in complete media for 16, 18, 20, or 24 hours. They were then stained with 7-AAD to gate in live cells and Annexin V, a PS-binding antibody, to assess PS externalization. Compared to untreated cells (with physiological ATP levels at about 10-100nM), ATP treatment significantly increased PS externalization on live (7-AAD-negative) EO771 cells two-fold (Fig 1E,F) (9). There were also more Annexin V-positive, 7-AAD-negative cells than necrotic cells, indicating this is not due to ATP-induced necrotic cell death (Supp Fig 1A). Live imaging across 24 hours with Annexin V as a readout of PS externalization using Incucyte showed a significant increase in PS externalization with ATP from hours 18.25-24 and overall (Fig 1G). Notably, ATP-treated EO771 cells were also able to activate a MerTK reporter cell line, reflecting the ability of these treated cells to not only externalize PS, but to also bind and activate MerTK (Supp Fig 1B) (36). These experiments revealed that EO771 cells significantly externalize PS in an ATP-dependent manner, potentially due to their upregulation of the P2X7 receptor, resulting in increased binding and activation of MerTK.

### Knockout of P2X7R in EO771 cells reduces ATP-induced PS externalization

To directly investigate the contribution of P2X7R to the aforementioned ATP-induced PS externalization and signaling, CRISPR-Cas9 was used to KO P2X7R in EO771 cells and generate single-cell clones. P2X7R KO was confirmed with Western blot (Fig 2A) and qPCR (Fig 2B). These P2X7R KO cells were found to maintain their basic cellular functions, such as proliferation (Fig 2C), metabolic activity (Fig 2D, Supp Fig 2A), adhesion (Supp Fig 2B,C), and tumorsphere formation (Supp Fig 2D-F), indicating this KO did not alter cell intrinsic signaling in EO771 cells.

**Figure 2.**
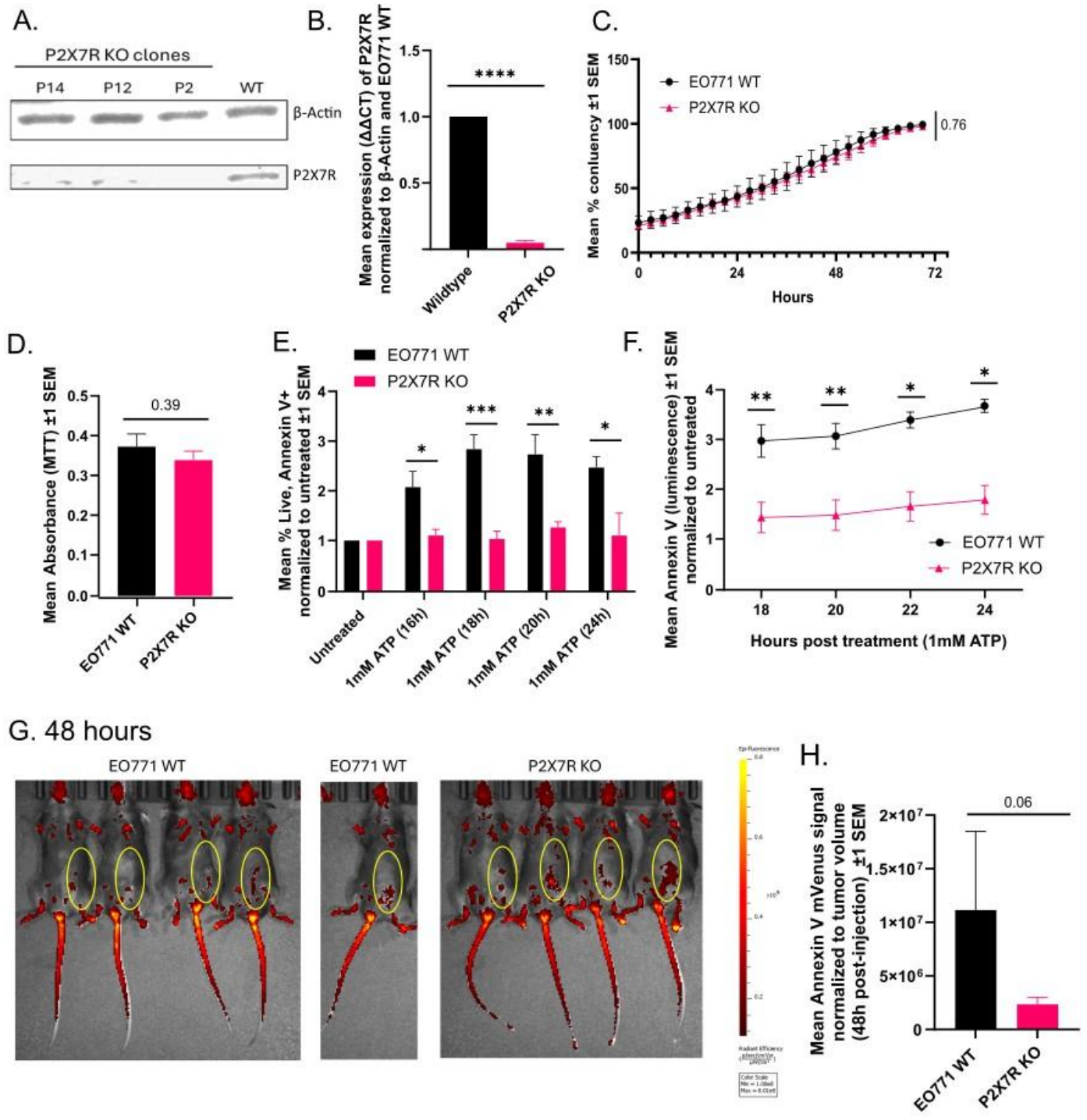
Knockout of P2X7R in EO771 cells rendered them unable to externalize PS upon ATP treatment. P2X7R KO was validated with western blot (A) and qPCR (independent-samples t-test, p<0.0001, two-tailed, n=6) (B). Gene expression was normalized to β-Actin (B). EO771 WT and P2X7R KO were assessed for proliferation rate using Incucyte every 3 hours for 69 hours (independent-samples t-test, p=0.76, two-tailed, n=3) (C). MTT assay was run on untreated EO771 WT and P2X7R KO cells (independent-samples t-test, p=0.39, two-tailed, n=18, N=3) (D). EO771 WT and P2X7R KO cells were treated with 1mM ATP for 16, 18, 20, or 24 hours, and PS externalization was quantified with Annexin V flow cytometry. The percentage of live, Annexin V-positive cells was normalized to untreated values (independent-samples t-test, p<0.05 (16 and 24 hours, n=5), p<0.001 (18 hours, n=4), p<0.01 (20 hours, n=7), two-tailed) (E). EO771 WT and P2X7R KO cells were treated with 1mM ATP. Annexin V was quantified using a dual reporter assay after 18, 20, 22, and 24 hours (independent-samples t-test, p<0.01 (18 and 20 hours), p<0.05 (22 and 24 hours), two-tailed, n=3) (F). C57BL/6J mice with EO771 WT or P2X7R KO tumors were injected intraperitoneally with 40 µg of purified Annexin V mVenus on day 27. 48 hours later, they were imaged using an IVIS Spectrum 2 (G), and tumors were measured. IVIS intensity was normalized to tumor volume (independent-samples t-test, p=0.06, two-tailed, n=5 (WT), n=4 (P2X7R KO)) (H). Data points reflect mean ±1 SEM. *=p<0.05, **=p<0.01, ***=p<0.001, ****=p<0.0001.

Since P2X7R functions as an ATP-activated, non-selective channel that allows Na^2+^ and Ca^2+^ influx and K^+^ efflux, we assessed ATP-mediated cytosolic Ca^2+^ uptake. The Ca^2+^ influx into the cytosol in the P2X7R KO cells was reduced compared to EO771 WT cells 150 seconds (Supp Fig 3A) to 180 minutes following ATP treatment (Supp Fig 3B), consistent with the fact that P2X7R rapidly transports Ca^2+^ into the cytosol following ATP binding. We also observed that TMEM16F KO EO771 cells externalize PS with ATP treatment to a similar level as EO771 WT cells (Fig 1H), and when extracellular Ca^2+^ is nominally removed from the media, EO771 WT cells still externalize PS with ATP treatment (Supp Fig 3C), further supporting that the PS externalization actions of the P2X7R in the TME are extracellular Ca^2+^ and TMEM16F-independent.

To further elucidate the impact of P2X7R KO in EO771 cells on ATP-mediated PS externalization, EO771 WT and P2X7R KO cells were treated with high-concentration ATP, and PS externalization was assessed. There was significantly less PS externalization after ATP treatment on the P2X7R KO cells compared to the EO771 WT (Fig 2E,F, Supp Fig 1C). However, P2X7R KO did not significantly affect necrosis after these treatments, again reflecting that this is not cell death-induced PS externalization (Supp Fig 1D). Additionally, cleaved caspase-3 following ATP treatment was also not significantly altered with the KO of P2X7R, supporting that the cells measured as live and Annexin V-negative are also not apoptotic (Supp Fig 1E). *In* vivo, EO771 WT tumors were seen to have more Annexin V binding to the tumor site than P2X7R tumors in C57BL/6J mice (Fig 2G,H, Supp Fig 2G). Overall, P2X7R was successfully knocked out of EO771 cells, and thus, the PS externalization response to ATP treatment was inhibited.

### P2X7R and Xk knockout or antagonism reduces tumor volume in multiple models

To assess the effects of P2X7R on tumor growth, EO771 WT and MC38 models were used, having shown the most upregulated P2X7R expression compared to other tumor lines (Fig 1A). P2X7R was knocked out of MC38 colon cancer cells by the same CRISPR-Cas9 method performed with the EO771 cells. KO was validated with qPCR (Supp Fig 4A), and baseline cellular function was confirmed using an adhesion assay (Supp Fig 4B,C). C57BL/6J mice were implanted with EO771 WT or P2X7R KO tumors in the mammary fat pad, or MC38 WT or P2X7R KO tumors in the flank, respectively. P2X7R KO significantly reduced tumor growth compared to WT tumors in two independent clones of EO771, as measured by tumor volume (Fig 3A-D), and tumor weights (Supp Fig 5A,B). P2X7R KO yielded significantly smaller tumors overall, and notably smaller tumor volumes at endpoint in MC38 tumors as well compared to MC38 WT (Fig 3E,F). Additionally, mice bearing EO771 WT tumors had a significantly lower probability of survival than P2X7R KO tumor-bearing mice (Supp Fig 5C). The MC38 model, which is known to be prone to metastasis, showed P2X7R KO tumor-bearing mice had significantly fewer lung metastases than MC38 WT tumor-bearing mice (Fig 3G), independent of tumor volume itself (Supp Fig 5D). These studies support that P2X7R promotes both tumor growth and metastasis in multiple cancer types. Once it was clear that KO of P2X7R reduced tumor growth, we sought to elucidate whether this result would also be seen with pharmacological inhibition of P2X7R. To interrogate the efficacy of a P2X7R inhibitor on reducing EO771 tumor volume, female C57BL/6J mice were implanted with EO771 WT tumors in the mammary fat pad. They were treated with either P2X7R antagonist AZD9056 or vehicle control 6 times over a 28-day period (Fig 3H). Analogous to the KO, tumors treated pharmacologically with AZD9056 had significantly smaller volumes compared to vehicle-treated tumors (Fig 3I,J). Further, AZD9056 treatment also yielded reduced tumor weight compared to vehicle treatment (Supp Fig 5E). Taken together, these findings reveal that P2X7R can be targeted pharmaceutically to reduce tumor burden.

**Figure 3.**
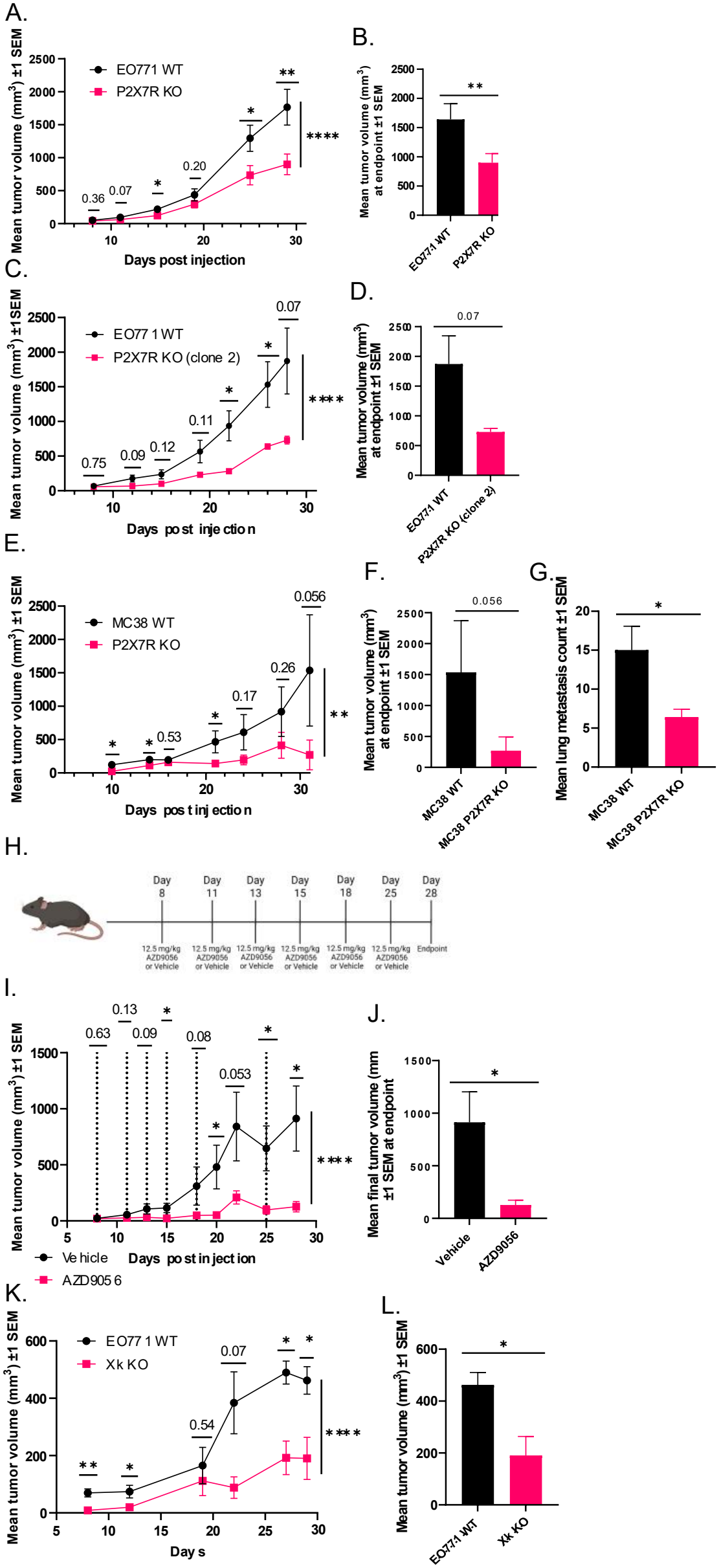
Knockout or inhibition of P2X7R or Xk results in smaller tumor volumes in EO771 and MC38 syngeneic tumor models. EO771 WT or P2X7R KO tumors were implanted into the mammary fat pad of female C57BL/6J mice. Tumor volumes were measured every 2-3 days until endpoint on day 29 (Factorial ANOVA, Day: p<0.0001, Genotype: p<0.0001, Interaction: p=0.195). Further analysis was performed for each time point with t-tests (independent-samples t-test, p<0.05 (Day 11, 15, and 25), p<0.01 (Day 29/endpoint), two-tailed, n=12 (WT), n=13 (P2X7R KO)) (A,B). The tumor study was repeated using a second P2X7R KO clone compared to EO771 WT tumors. Tumor volumes were measured every 2-3 days until endpoint on day 28 (Factorial ANOVA, Day: p<0.0001, Genotype: p<0.0001, Interaction: p<0.05, n=6 (WT), n=4 (P2X7R KO)). Further testing was again performed to identify differences on each day (independent-samples t-test, p<0.05 (Day 22 and 26), p=0.07 (Day 28/endpoint), two-tailed) (C,D). Male C57BL/6J mice were implanted with MC38 WT or P2X7R KO tumors in the flank. Tumors were measured every 2-3 days until endpoint on day 31 (Factorial ANOVA, Day: p<0.05, Genotype: p<0.01, Interaction: p=0.304, n=5). Follow-up testing was performed for each day (independent-samples t-test, p<0.05 (Day 10 and 14), two-tailed; two-sample Wilcoxon Test, p<0.05 (Day 21), p=0.056 (Day 31/endpoint) (E,F). At endpoint, lungs were removed, preserved in Bouin’s solution, and metastases were counted (independent-samples t-test, p<0.05, two-tailed, n=5) (G). EO771 WT tumors were implanted into the mammary fat pad of female C57BL/6J mice. The mice were then treated with either P2X7R antagonist AZD9056 or vehicle control intraperitoneally on days 8, 11, 13, 15, 18, and 25 (H). Tumor volumes were measured every 2-3 days until endpoint on day 28 (Factorial ANOVA, Day: p<0.001, Treatment: p<0.0001, Interaction: p<0.01, n=4 (vehicle), n=6 (AZD9056)) and further testing was performed for each day (independent-samples t-test, p<0.05, two-tailed) (I,J). Dotted lines represent treatment days (I). EO771 WT or Xk KO tumors were implanted into the mammary fat pad of C57BL/6J mice. Tumor volumes were measured every 2-4 days (Factorial ANOVA, Day: p<0.0001, Genotype: p<0.0001, Interaction: p<0.05, n=3 (WT), n=5 (Xk KO)) and each day was compared by treatment as well (independent-samples t-test, p<0.01 (Day 8), p<0.05 (Day 12, 27, and 29/endpoint, two-tailed) (K,L). Data points reflect mean ±1 SEM. *=p<0.05, **=p<0.01, ***=p<0.001, ****=p<0.0001.

These experiments indicated that P2X7R influences solid tumor growth, however, it was still unclear whether this effect was PS-mediated. The scramblase responsible for P2X7R-induced PS externalization, Xk, was knocked out of EO771 cells and validated with qPCR (Supp Fig 4D) and Western blot (Supp Fig 4E). It was also confirmed that without Xk, PS was not externalized with ATP treatment (Supp Fig 4F). To elucidate how this Xk KO impacted tumor growth and the TME composition, EO771 WT or Xk KO tumors were implanted in the mammary fat pad of female C57BL/6J mice. As seen with the P2X7R KO tumors, Xk KO tumors had significantly smaller volumes versus EO771 WT tumors (Fig 3K,L). Altogether, these studies showed that P2X7R and Xk both yield a reduction in EO771 tumor volume, revealing that this P2X7R-related tumor growth is potentially related to PS externalization.

### P2X7R’s effect on EO771 tumors is macrophage-dependent, and B-, T-, and NK cell-independent

To further interrogate the importance of each immune cell type in P2X7R-dependent tumor growth, multiple mouse strains were used: NOD/SCID mice lacking B and T cells and functional NK cells, Rag1 KO mice lacking mature B and T cells, and GM-CSF KO mice unable to perform emergency myelopoiesis and thus lacking mature tissue resident myeloid cells such as terminally differentiated macrophages and classical dendritic cells. Female NOD/SCID or Rag1 KO mice were implanted with EO771 WT or P2X7R KO tumors in the mammary fat pad. Similar to what was seen in C57BL/6J mice, P2X7R KO significantly reduced tumor volume compared to EO771 WT tumors (Fig 4A-D) and significantly reduced tumor weight in the NOD/SCID mice (Supp Fig 5F). These studies reveal that P2X7R’s effect on tumor growth is myeloid rather than lymphoid cell-dependent. To further interrogate the importance of myeloid cells in this P2X7R-promoted tumor growth, female GM-CSF KO mice were implanted with EO771 WT or P2X7R KO tumors. In contrast to the other mouse strains used, P2X7R KO tumors grew significantly larger than EO771 WT tumors in these mice (Fig 4E,F). P2X7R KO tumors also weighed significantly more than the EO771 WT (Supp Fig 5G). These tumor studies revealed that the impact of P2X7R on tumor growth requires functional emergency myelopoiesis and macrophage polarization, not B, T, or NK cells.

**Figure 4.**
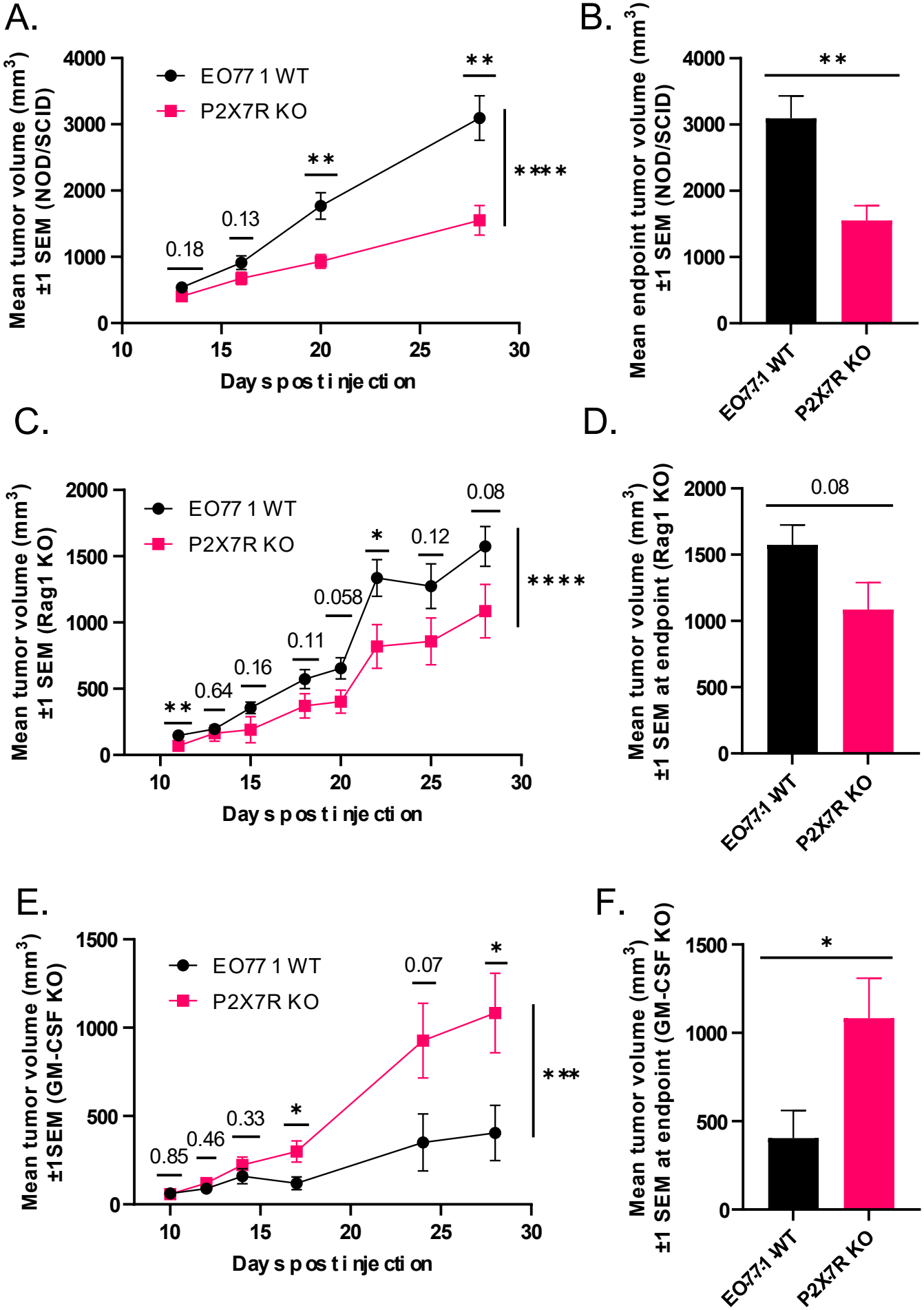
P2X7R KO tumors have reduced growth compared to EO771 WT in a NOD/SCID and Rag1 KO mouse model, and increased growth in a GM-CSF KO mouse model. EO771 WT or P2X7R KO tumors were implanted into the mammary fat pad of female NOD/SCID mice. Tumors were measured every 2-4 days until endpoint on day 28 (Factorial ANOVA, Day: p<0.0001, Genotype: p<0.0001, Interaction: p<0.01, n=5) and genotypes were compared on each day as well (independent-samples t-test, p<0.01, two-tailed, n=5) (A,B). EO771 WT or P2X7R KO tumors were also implanted in the mammary fat pad of female Rag1 KO mice. Tumors were measured every 2-3 days (Factorial ANOVA, Day: p<0.0001, Genotype: p<0.0001, Interaction: p=0.268, n=6) and genotypes were compared on each day for tumor volume (two-sample Wilcoxon Test, p<0.01 (Day 11); independent-samples t-test, p<0.05 (Day 22), p=0.08 (Day 28/endpoint), two-tailed, n=6) (C,D). EO771 WT or P2X7R KO tumors were then implanted in the mammary pad of GM-CSF KO female mice. Tumors were measured every 2-4 days (Factorial ANOVA, Day: p<0.0001, Genotype: p<0.001, Interaction: p<0.05, n=5 (WT), n=6 (P2X7R KO)), and tumor volumes by genotype were compared on each day (independent-samples t-test, p<0.05, two-tailed) (E,F). Data points reflect mean ±1 SEM. *=p<0.05, **=p<0.01, ***=p<0.001, ****=p<0.0001.

### Solid tumors with P2X7R or Xk knockout have inflammatory M1-like macrophage polarization in the TME

The mouse models used in tumor studies (Figure 4) indicate that myeloid cells are likely more important for P2X7R’s influence on tumor growth than T, B, or NK cells. To assess the cellular frequency of immune cells in P2X7R KO tumors compared to the EO771 WT in immunocompetent C57BL/6J mice, flow cytometry was performed. While there was no change in multiple immune cell types, including T cells and neutrophils, there was a notable increase in macrophages (CD45+, F4/80+) in P2X7R KO tumors versus EO771 WT and a significant decrease in dendritic cells (Fig 5A). Moreover, P2X7R KO tumors had more M1-like macrophages than M2-like macrophages, and more M1-like macrophages than EO771 WT tumors as measured by CD206 staining (Fig 5B). In the MC38 WT and P2X7R KO tumors, the overall immune cell types present did not differ significantly between the MC38 WT and P2X7R KO (Fig 5C). However, they differed in macrophage polarization, whereby P2X7R KO tumors had significantly more M1-like and notably fewer M2-like macrophages than the MC38 WT tumors (Fig 5D). This resulted in a larger ratio of M1-like to M2-like macrophages in P2X7R KO tumors compared to MC38 WT tumors (Supp Fig 5H). Intriguingly, P2X7R KO tumors also had a significantly lower percentage of TGF-β-positive cells than MC38 WT tumors (Supp Fig 5I). Both EO771 and MC38 models show that P2X7R promotes tumor growth by polarizing macrophages towards an anti-inflammatory M2-like phenotype.

**Figure 5.**
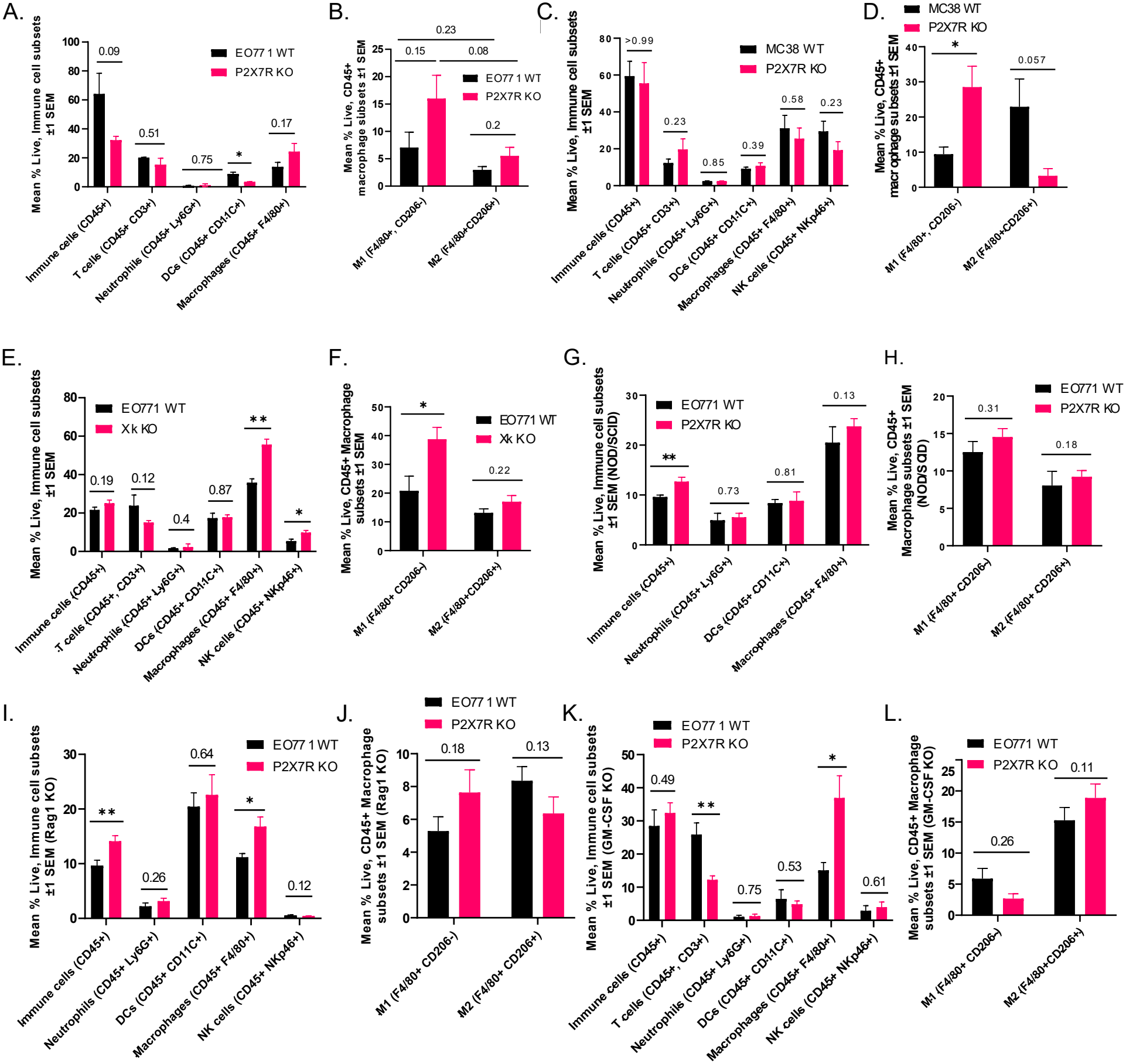
P2X7R or Xk knockout in tumor cells polarizes macrophages towards an inflammatory M1-like phenotype. EO771 WT or P2X7R KO tumors were implanted into the mammary fat pad of female C57BL/6J mice. On day 29, tumors were processed for flow cytometry. The percentage of live immune cells, T cells, neutrophils, dendritic cells (DCs), and macrophages was quantified (independent-samples t-test, p=0.09 (immune cells), p=0.51 (T cells), p=0.75 (neutrophils), p<0.05 (dendritic cells), p=0.17 (macrophages), two-tailed, n=3) (A). Macrophages were further grouped as M1- and M2-like (independent-samples t-test, p=0.08 (P2X7R KO M1 vs M2), p=0.23 (EO771 WT M1 vs M2), p=0.15 (M1 EO771 WT vs P2X7R KO), p=0.2 (M2 EO771 WT vs P2X7R KO), two-tailed, n=3) (B). Male C57BL/6J mice were implanted with MC38 WT or P2X7R KO tumors in the flank. Tumors at endpoint were processed for flow cytometry analysis. The percentage of live immune cells, T cells, neutrophils, dendritic cells (DCs), macrophages, and NK cells was quantified in tumors (two-sample Wilcoxon Test, p>0.99 (immune cells); independent-samples t-test, p=0.23 (T cells), p=0.85 (neutrophils), p=0.39 (dendritic cells), p=0.58 (macrophages), p=0.23 (NK cells), two-tailed, n=4 (WT), n=3 (P2X7R KO) (C). The macrophage population was then broken down into M1- and M2-like polarization states (M1: independent-samples t-test, p<0.05, two-tailed; M2: two-sample Wilcoxon Test, p=0.057, n=4 (WT), n=3 (P2X7R KO)) (D). EO771 WT or Xk KO tumors were implanted into the mammary fat pad of C57BL/6J mice. At endpoint (day 29), tumors were removed and flow cytometry was run. The percentage of live, immune cells, T cells, neutrophils, dendritic cells (DCs), macrophages, and NK cells were calculated for each tumor (independent-samples t-test, p=0.19 (immune cells), p=0.12 (T cells), p=0.87 (dendritic cells), p<0.01 (macrophages), p<0.05 (neutrophils), two-tailed; two-sample Wilcoxon Test, p=0.40 (neutrophils), n=3 (WT), n=4 (Xk KO)) (E). The macrophage population was further divided into M1- and M2-like (independent-samples t-test, p<0.05 (M1), p=0.22 (M2), two-tailed, n=3 (WT), n=4 (XK KO)) (F). EO771 WT or P2X7R KO tumors were implanted into the mammary fat pad of female NOD/SCID mice. Tumors were processed for flow cytometry, looking at the percentage of live, immune cells, neutrophils, dendritic cells (DCs), and macrophages (independent-samples t-test, p<0.01 (immune cells, p=0.73 (neutrophils), p=0.81 (dendritic cells), two-tailed; two-sample Wilcoxon test, p=0.13 (macrophages), n=5 (G). The macrophage population was further gated into M1- and M2-like subtypes (M1: independent-samples t-test, p=0.31, two-tailed; M2: two-sample Wilcoxon Test, p=0.18, n=5) (H). EO771 WT or P2X7R KO tumors were also implanted in the mammary fat pad of female Rag1 KO mice. Tumors were further analyzed using flow cytometry. The percentage of live, immune cells, neutrophils, dendritic cells (DCs), macrophages, and NK cells was identified in each tumor sample (independent-samples t-test, p<0.01 (immune cells), p=0.26 (neutrophils), p=0.64 (DCs), p<0.05 (macrophages), p=0.12 (NK cells), two-tailed, n=6) (I). The macrophages were further divided into M1- and M2-like subtypes (M1: independent-samples t-test, p=0.18, two-tailed; M2: two-sample Wilcoxon Test, p=0.13, n=6) (J). EO771 WT or P2X7R KO tumors were then implanted in the mammary pad of GM-CSF KO female mice. The tumor cells were further identified as live, immune cells, T cells, neutrophils, dendritic cells (DCs), macrophages, and NK cells (independent-samples t-test, p=0.49 (immune cells), p<0.01 (T cells), p=0.53 (dendritic cells), p<0.05 (macrophages) two-tailed; two-sample Wilcoxon Test, p=0.75 (neutrophils), p=0.61 (NK cells), n=4 (WT), n=6 (P2X7R KO)) (K). Macrophages were further divided into M1- and M2-like subtypes (two-sample Wilcoxon Test, p=0.26 (M1), p=0.11 (M2), n=4 (WT), n=6 (P2X7R KO)) (L). Data points reflect mean ±1 SEM. *=p<0.05, **=p<0.01, ***=p<0.001, ****=p<0.0001.

Comparison of the TME breakdown of EO771 WT and Xk KO tumors showed no differences in multiple immune cell types, however, there was a significant increase in both macrophages and NK cells in Xk KO tumors versus the EO771 WT (Fig 5E). In this macrophage population, there were more M1-like macrophages in the Xk KO tumors than the EO771 WT, and no significant difference in M2-like macrophages (Fig 5F), similar to what was observed in the EO771 P2X7R KO tumors (Fig 5B). This supports the notion that Xk and P2X7R KO tumors might act through the same pathway, as both resulted in macrophage polarization towards an inflammatory M1-like phenotype.

When looking at EO771 WT and P2X7R KO TMEs in NOD/SCID mice, there were significantly more immune cells in the P2X7R KO compared to the EO771 WT, and notably more macrophages as well (Fig 5G). There were slightly more M1-like and M2-like macrophage subtypes in the P2X7R KO tumors compared to the EO771 WT, but no significant differences (Fig 5H). In the Rag1 KO mice, P2X7R KO tumors had significantly more immune cells overall and significantly more macrophages versus EO771 WT tumors (Fig 5I). In terms of macrophage polarization, EO771 WT tumors had fewer M1-like macrophages and more M2-like macrophages compared to the P2X7R KO tumors (Fig 5J). This resulted in a significantly higher ratio of M1-like to M2-like macrophages in the P2X7R KO samples compared to EO771 WT (Supp Fig 5J). The immune breakdown of GM-CSF KO mice showed that P2X7R KO had significantly fewer T cells and significantly more macrophages compared to EO771 WT (Fig 5K). P2X7R KO tumors also had notably less M1-like macrophages and more M2-like macrophages than EO771 WT (Fig 5L). Thus, EO771 WT tumors had a notably higher ratio of M1- to M2-like macrophages compared to the P2X7R KO (Supp Fig 5K). GM-CSF KO mice also showed that P2X7R KO tumors had more TGF-β-positive cells than EO771 WT tumors (Supp Fig 5L). These mouse models show that P2X7R KO still polarizes macrophages towards an inflammatory state, even in the absence of T, B, or NK cell activity, and that emergency macrophage polarization, including production of an increased number of macrophages and their subsequent differentiation, is needed for the KO of P2X7R to successfully polarize these macrophages to an M1-like state (43).

### Single-cell RNA sequencing supports macrophage polarization towards pro-inflammatory in P2X7R KO tumors, and a reduction in metastasis markers

Comparing EO771 WT and P2X7R KO tumors showed a clear impact of P2X7R expression on tumor growth and polarization of macrophages towards an M2-like phenotype (Fig 5). To investigate the signaling and cellular makeup of these EO771 WT and P2X7R KO tumors on a cell-by-cell basis and to validate the findings from the flow cytometry experiments, single-cell RNA sequencing was used. Cell types within the TME of each tumor were first plotted on a UMAP (Fig 6A,B). They were then plotted specifically for macrophages. Consistent with flow cytometry profiling, the UMAP of macrophages in each tumor revealed that there were more macrophages overall in the P2X7R KO tumor versus the EO771 WT (Fig. 6C). Moreover, when M1 and M2 marker expression was assessed in each tumor, the P2X7R KO tumor had more M1 markers (Tnf, Cxcl10, Irf1) upregulated than the EO771 WT tumor (Fig 6D,E). Additionally, the P2X7R KO tumor had M1 markers expressed in more cells than M2 markers (Arg1, Mrc1, Cd163, Retnla, Chil3, Il10, Ccl22) (Fig 6E). When these two macrophage subsets were then plotted, P2X7R KO had more M1-like macrophages overall and higher expression of these M1 macrophage markers than the EO771 WT (Fig 6F). Neither tumor type had high M2 marker expression, and M2-like macrophages were only a small number of cells (Fig 6G). Furthermore, when markers for metastasis were assessed in these samples, the EO771 WT tumor showed upregulation of more metastasis-related genes than the P2X7R KO tumor (Fig 6H,I). And macrophage-attracting chemokine Ccl5 was upregulated in more cell types in the P2X7R KO tumor compared to the EO771 WT, while the WT tumor had more Cxcl12 expression (Supp Fig 6A,B). Altogether, this showed P2X7R KO tumors have more macrophages, attract more macrophages with Ccl5, and these macrophages are polarized towards an M1-like phenotype, further supporting the tumor flow cytometry performed earlier.

**Figure 6.**
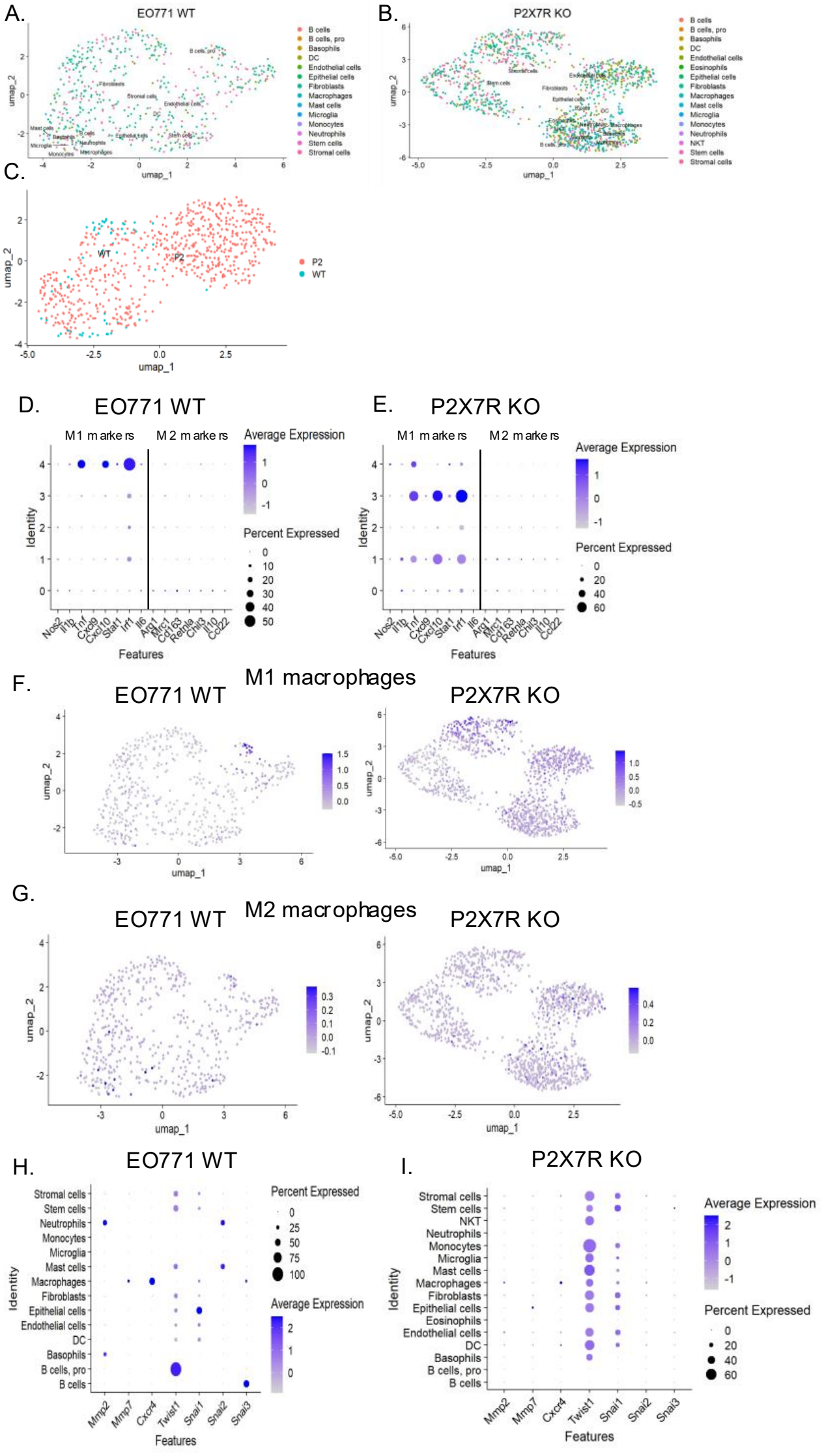
Single-cell RNA sequencing revealed that P2X7R KO tumors have more M1-like polarized macrophages and fewer metastasis and fibrosis markers compared to EO771 WT. UMAPs were generated of the cellular makeup of EO771 WT (A) and P2X7R KO (B) tumors using ImmGen data as a reference (n=1 tumor per genotype) (A,B). A UMAP plot of each tumor’s macrophages was generated for both the EO771 WT (WT) and P2X7R KO (P2) tumors (C). Dot plots were created for the EO771 WT and P2X7R KO tumors, showing the expression of M1 and M2 marker genes in each tumor (D,E). UMAP plots of either M1 marker-expressing cells (F) or M2 marker-expressing cells (G) were generated for each tumor. Dot plots were generated showing expression of metastasis-related markers per cell type in EO771 WT (H) and P2X7R KO (I) tumors.

All in all, these studies reveal a novel role for P2X7R on tumor cells whereby P2X7R is bound by extracellular ATP and externalizes PS through scramblase Xk. This results in TME polarization toward immunosuppression via an M2-like macrophage phenotype, as well as promoting tumor growth and metastasis.

## Discussion

The constitutive and dysregulated externalization of PS in the tumor microenvironment (TME) of solid tumors provides an important immunosuppressive signal that inhibits host anti-tumor immunity. Apoptotic cells are known to externalize PS through scramblase Xkr8 in a caspase 3- and 7-mediated manner, providing a signal for macrophages to efferocytose dead cells. PS-mediated efferocytosis in the TME, mainly through TAM receptors such as MerTK, promotes immunosuppressive M2-like macrophage polarization, immature dendritic cell tolerization, and regulatory T cell expansion (44). The high degree of efferocytosis in the TME leads to chronic efferocytic clearance of apoptotic cells by tumor-associated macrophages that produce cytokines, TGF-β, and chemokines that promote immune escape and tumor progression. While therapies have been developed attempting to target tumor-externalized PS with monoclonal antibodies, they have not been successful in a clinical setting (45). A better understanding of the events within the TME leading to PS externalization is needed to link PS and immune escape, and for the development of new therapeutics that target PS externalization.

In addition to scramblase Xkr8, calcium-activated scramblase TMEM16F has also been studied in recent years in a protumoral context. In addition to the high tumor apoptotic index mentioned above, the TME also has high levels of intracellular calcium, allowing for chronic TMEM16F activation. Interestingly, genetic ablation of either of these scramblases in murine cancer was seen in previous studies to result in reduced tumor volumes, as well as macrophage polarization towards pro-inflammatory M1 macrophages, decreased TGF-β levels, increased cytotoxic T cells, and more NK cell activity (6, 7, 46). These studies suggest that both scramblases contribute to tumor PS externalization and immune polarization, however in both cases, tumors still grew with the KO, presenting a possibility for more mechanisms at play in TME PS externalization.

The above-mentioned mechanisms for PS externalization in the TME present intracellular triggers, including caspase/Xkr8-mediated PS externalization and calcium/TMEM16F-mediated PS externalization. However, it is also known that extracellular ATP externalizes PS upon binding P2X7R through the scramblase Xk (31, 33). Under basal conditions, the extracellular ATP concentration is low (10-100nM), while the TME is known to have highly elevated concentrations, reaching hundreds of micromolar (8, 9, 47). This is due, in part, to the high amount of glycolysis and oxidative phosphorylation occurring and producing ATP. Additionally, the high apoptotic and necrotic index within the TME releases ATP from dead cells. The upregulation of a number of Connexin, Pannexin, maxi-ion, and other ATP transporting channels also contributes to a high concentration of ATP (10, 12–16, 48).

P2X7R and extracellular ATP have had many studies performed on their roles in the TME. With respect to the immunomodulatory function, ATP can be pro-inflammatory via its role in immunogenic cell death and the inflammasome (9, 25). However, ATP can also be associated with a tolerogenic immune state. This includes the degradation of ATP into immunosuppressive adenosine through CD73 and CD39, as well as the polarization of macrophages in the TME towards a tumor-associated M2-like phenotype (9, 49). Our study shows that KO of P2X7R or Xk reduce tumor cell and TME PS externalization, and reduce tumor size via altering the immune microenvironment, supporting that ATP, P2X7R, and PS contribute to immune modulation in the TME.

Our present study supports a mechanism whereby PS is externalized by P2X7R and Xk, resulting in macrophage polarization towards an M2-like phenotype, in a host immune context-dependent manner. In the case of cytosolic Ca^2+^, our present results show that KO of P2X7R suppresses both the early physiological effects (1-3 minutes) and protracted effects (up to 3 hours) of calcium influx. Additionally, TMEM16F KO cells were still able to externalize PS with ATP treatment. We have also shown that P2X7R KO in EO771 cells reduces PS externalization both *in vitro* and *in vivo*.

Finally, our study points to a novel mechanism of P2X7R in the TME that promotes immune evasion independent of B, T, and NK cell activation. We found that P2X7R and Xk suppress tumor growth and polarize the TME towards pro-inflammatory M1-like macrophage polarization. When these EO771 WT and P2X7R KO tumors were implanted into NOD/SCID and Rag1 KO mice, there was again a reduction in tumor size with the P2X7R KO compared to the EO771 WT tumors. This shows that the mechanism P2X7R is acting through is not B, T, or NK cell-based, but more likely myeloid cell polarization. Furthermore, GM-CSF KO mice that cannot polarize their myeloid cells in emergencies such as viral infection or tumor growth grew larger P2X7R KO tumors than EO771 WT. This reversal of the tumor growth phenotype in GM-CSF KO mice suggests tumor cell P2X7R signaling does not exert a uniformly protumoral effect but instead interacts with host immune responses to shape tumor progression. These findings highlight the potential importance of GM-CSF-dependent myeloid responses in determining the biological and therapeutic consequences of targeting P2X7R in solid tumors. Taken together, these studies reveal the host immune context-dependent immunological mechanism through which P2X7R promotes tumor growth, whereby macrophages are polarized towards an immunosuppressive M2-like phenotype through upregulated M2 markers such as Arg1, IL10, and Cd163, while M1 markers are downregulated, including Tnf, Cxcl10, and Irf1, allowing the tumor to evade immune attack, grow, and metastasize (Fig 7).

**Figure 7.**
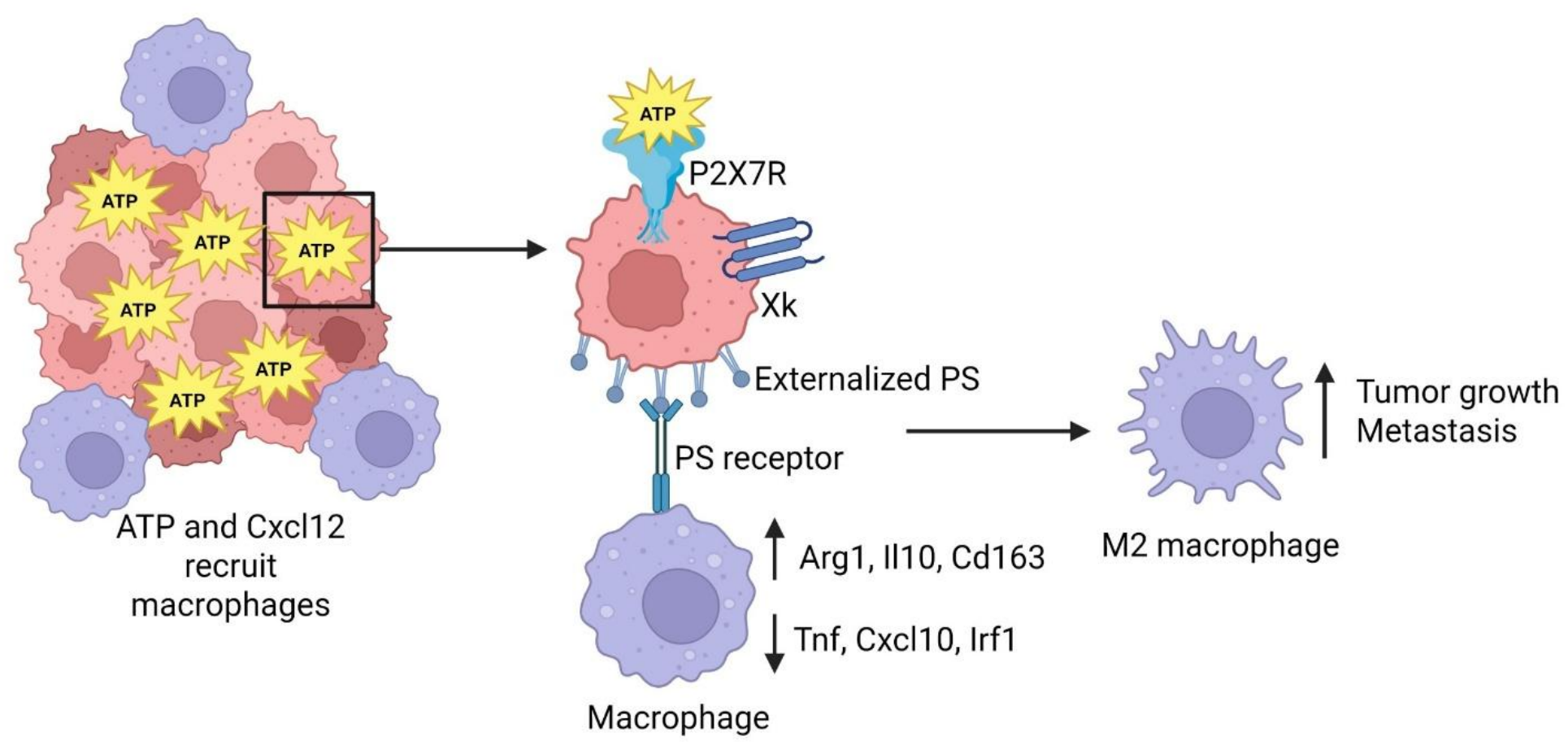
Working model of how P2X7R promotes tumor growth and M2 macrophage polarization. Tumors have high concentrations of extracellular ATP. This extracellular ATP, along with Cxcl12, recruits macrophages to the tumor site. ATP binds and activates P2X7R, activating the scramblase Xk to externalize PS on the tumor cell surface. The exposed PS may be bound by PS receptors, resulting in increased M2 markers, including Arg1, Il10, and Cd163, and decreased M1 markers, including Tnf, Cxcl210, and Irf1. This results in the polarization of macrophages in the TME towards immunosuppressive M2-like tumor-associated macrophages, promoting tumor growth and metastasis.

In summary, this study adds another mechanism for PS externalization and immune polarization in the tumor microenvironment and expands on the rationale for targeting PS scramblases or the P2X7R for cancer therapeutics. Better mechanistic assessment and insight into the P2X7R-mediated Xk activation mechanism may offer new therapeutics expected to polarize macrophages within the TME towards inflammatory and activate host anti-tumor immunity.

## Acknowledgements

We thank members of our laboratory and the laboratory of Dr. Sergei Kotenko for helpful discussions. This work was supported in part by National Institutes of Health (NIH) R01 CA260137-01A1 from the National Cancer Institute to RBB, New Jersey Commission on Cancer Research (COCR26PRF022) to AA, American Heart Association Career Development Award (932684), American Heart Association Bridge Career Development Award (26BCDA1622679), National Institutes of Health (NIH) grant R01HL173018, and the New Jersey Commission on Brain Injury Research Grant (CBIR26IRG013) to M.A. Lillo. RBB discloses that he is a cofounder of a biotechnology company called Targeron Therapeutics that aims to develop PS-targeting IFNs for anti-cancer and anti-viral applications.

