## Supplemental Data for "P2X7R promotes solid tumor growth and immune evasion through phosphatidylserine externalization and macrophage polarization"

### Supplemental tables and figures

| Gene | Primer |
| --- | --- |
| mP2RX1 Forward | GACTTGCGTTCCCACATTGC |
| mP2RX1 Reverse | TGGAAGCCACACACTGAGTC |
| mP2RX2 Forward | CGTCCCACACTTTGTGTTCC |
| mP2RX2 Reverse | ATCCTGGTCTCTCCAGGGTTG |
| mP2RX3 Forward | ACATTAAAGCCAGCTCTCCCC |
| mP2RX3 Reverse | CCCATTCCCCTCCATTGAGTC |
| mP2RX4 Forward | TAAATCAGGCGACCGTGCTG |
| mP2RX4 Reverse | AAGGCAAGACGCTCACACTT |
| mP2RX5 Forward | CTAGGGTGGTCCTTCTCCCG |
| mP2RX5 Reverse | TGCTCCATCCCAGGCTATTTC |
| mP2RX6 Forward | GAGAGGCCGGTTTCTACTGG |
| mP2RX6 Reverse | AGTGAGGCAGAACCCAGTGT |
| mP2X7R Forward | AGCACGAATTATGGCACCGT |
| mP2X7R Reverse | CCCCACCCTCTGTGACATTCT |
| mP2RY1 Forward | CACGAGTTTGTGAAGGCACG |
| mP2RY1 Reverse | AGACTCACGACTTTCTTCTTTGG |
| mP2RY2 Forward | GGGAGAGTAGTGTAGCTGATGA |
| mP2RY2 Reverse | GTCCTTGAGATCATGAGGCTTG |
| mP2RY4 Forward | CTGGACAGTCATCTTCTCGGCT |
| mP2RY4 Reverse | TTCGGCGTTCAACAGTCTTGCC |
| mP2RY6 Forward | TGGTGGCCAGAGTAAAATTCCA |
| mP2RY6 Reverse | ATGTTGGCCCTATGGCTCCT |
| mXK Forward | AAAGTGCCTGTGGTTCACTT |
| mXK Reverse | TGTCACAATTTCTTCTTCAGTTGT |
| mActbForward | GGCTGTATTCCCCTCCATCG |
| mActb Reverse | CCAGTTGGTAACAATGCCATGT |

**Supplemental Table 1. qPCR primers used in the experiments in this paper.**

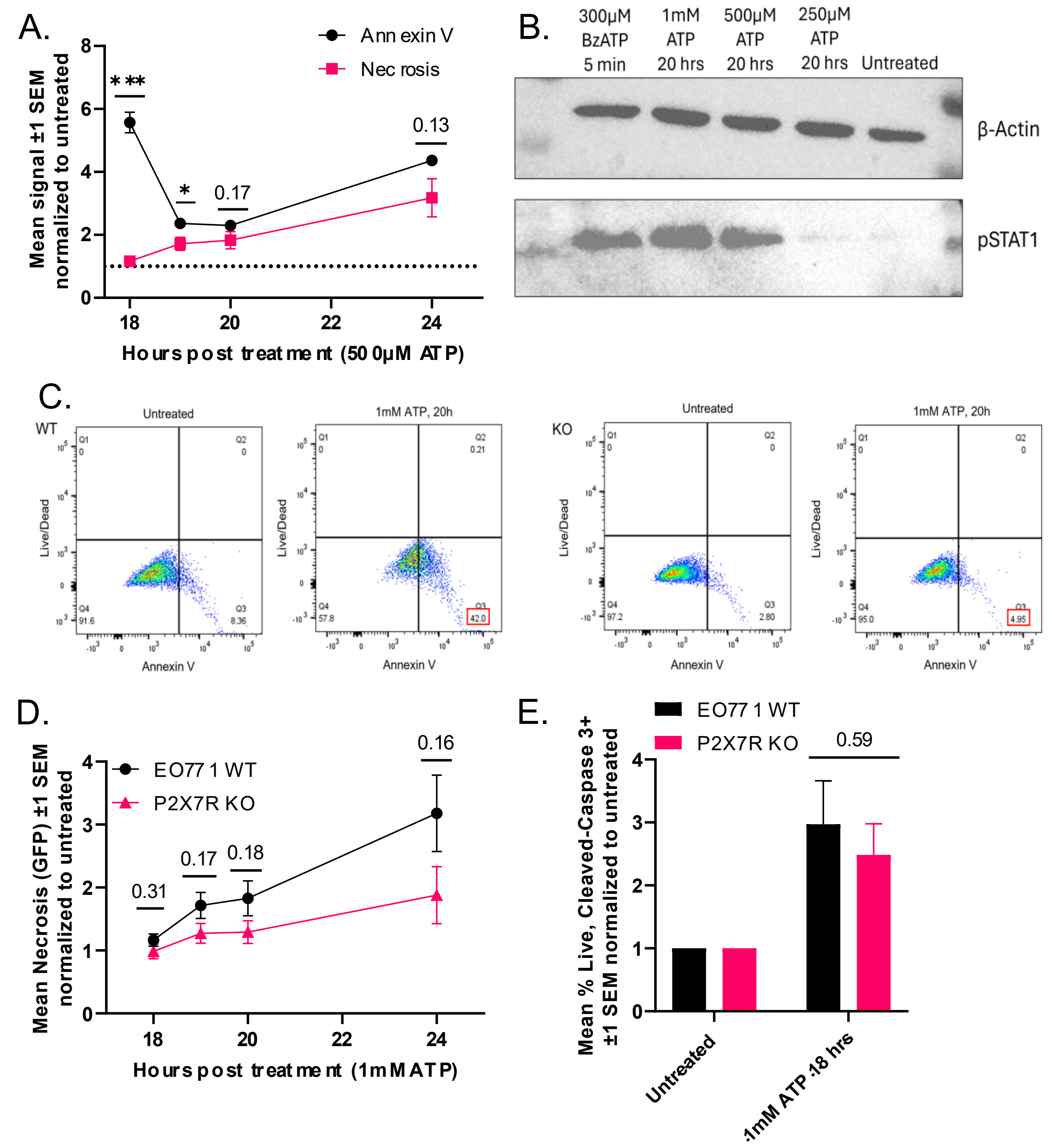


**Supplemental Figure 1. ATP does not induce significant changes in necrosis between EO771 WT or P2X7R KO cells.**

EO771 WT cells were treated with 1mM ATP. Annexin V and necrosis were assessed with a dual reporter assay after 18, 20, 22, and 24 hours (independent-samples t-test, $p<0.001$ (18 hours), $p<0.05$ (19 hours), $p=0.17$ (20 hours), $p=0.13$ (24 hours), two-tailed, $n=3$) (A). EO771 cells were treated with either 300 μM BzATP for 5 minutes, 250 μM, 500 μM, or 1mM ATP for 20 hours, or left untreated. They were then added to the MerTK receptor reporter cell line for 30 minutes. pSTAT1 signal was assessed with western blot (B). Flow scatter plots representing an n of 1 replicate are shown reflecting Annexin V binding intensity after 20 hours of ATP treatment compared to 20 hours untreated EO771 WT and P2X7R KO cells (C). EO771 WT and P2X7R KO cells were treated with 1mM ATP. Necrosis was quantified with a dual reporter assay after 18, 20, 22, and 24 hours, and normalized to untreated cells (independent-samples t-test, $p=0.31$ (18 hours), $p=0.17$ (20 hours), $p=0.18$ (22 hours), $p=0.16$ (24 hours), two-tailed, $n=3$) (D). EO771 WT and P2X7R KO cells were treated with 1mM ATP for 18 hours. Cleaved caspase-3 was then measured with intracellular flow cytometry and normalized to untreated cells (independent-samples t-test, $p=0.59$, two-tailed, $n=3$) (E). Data points reflect mean $\pm 1$ SEM. *=$p<0.05$, **=$p<0.01$, ***=$p<0.001$, ****=$p<0.0001$.

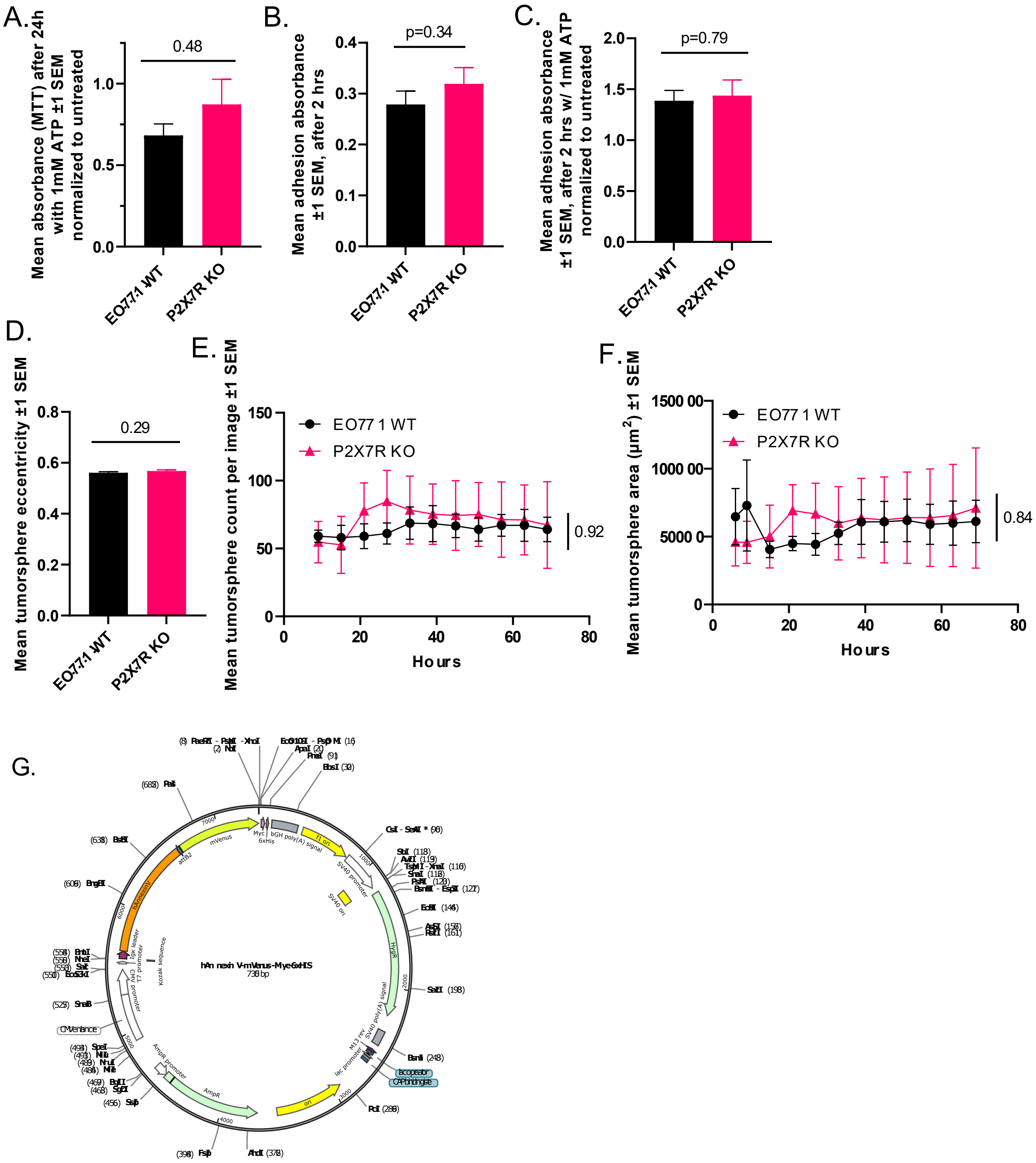


**Supplemental Figure 2. There are no differences in intrinsic cellular functions between EO771 WT and P2X7R KO cells.**

An MTT assay was run on EO771 WT and P2X7R KO cells treated with 1mM ATP for 24 hours (two-sample Wilcoxon Test, $p=0.48$, $n=9$, $N=3$) (A). An adhesion assay was run on EO771 WT and P2X7R KO cells 2 hours after plating, either left untreated (independent-samples t-test,

$p=0.34$, two-tailed, $n=15$, $N=3$) (B) or treated with 1mM ATP (independent-samples t-test, $p=0.79$, two-tailed, $n=15$, $N=3$) (C). Incucyte was used to assess the eccentricity (D), count per image (E), and area (F) of EO771 WT and P2X7R KO tumorspheres embedded in Matrigel (independent-samples t-test, $p=0.29$ (eccentricity), $n=24$ (D), $p=0.92$ (count), $n=3$ (E), $p=0.84$ (area), $n=3$ (F), two-tailed). Plasmid map for Annexin V mVenus (G). Data points reflect mean $\pm 1$ SEM. *=$p<0.05$, **=$p<0.01$, ***=$p<0.001$, ****=$p<0.0001$.

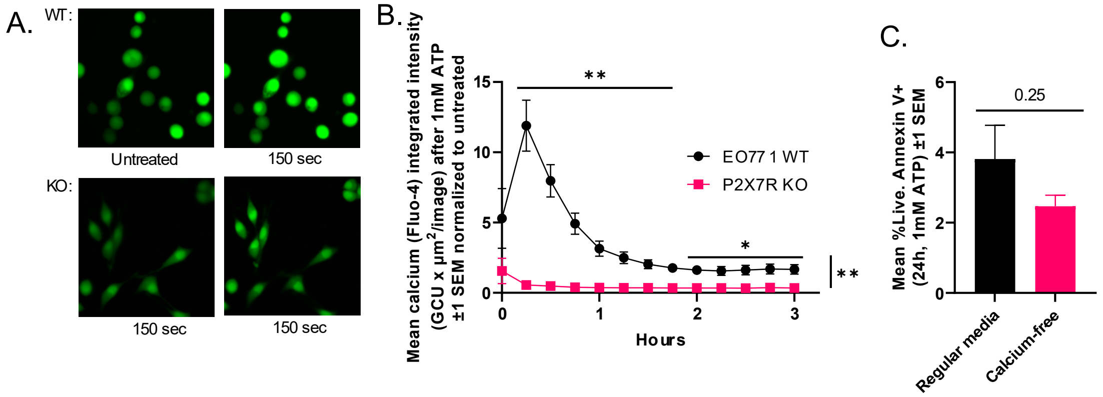



**Supplemental Figure 3. ATP- and P2X7R-induced PS externalization is TMEM16F- and calcium-independent.**

EO771 WT and P2X7R KO cells were stained with Fluo-4 AM and treated with 33.33 μM ATP. Images shown are stained cells before ATP addition and 150 seconds after (A). EO771 WT and P2X7R KO cells were stained with Fluo-4 AM. They were then treated with 1 mM ATP, and Incucyte readings were taken every 15 minutes for 3 hours (Overall: one-way ANOVA, $p<0.01$; Hourly: independent-samples t-tests, $p<0.01$ (0 to 105 minutes), $p<0.05$ (120 minutes to 3 hours), Bonferroni corrected, two-tailed, $n=3$) (B). EO771 WT cells were treated with 1mM ATP for 24 hours in either regular DMEM or nominally calcium-free DMEM. Flow cytometry was then used to assess PS externalization (independent-samples t-test, $p=0.25$, two-tailed, $n=3$) (C). Data points reflect mean ±1 SEM. *=$p<0.05$, **=$p<0.01$, ***=$p<0.001$, ****=$p<0.0001$.

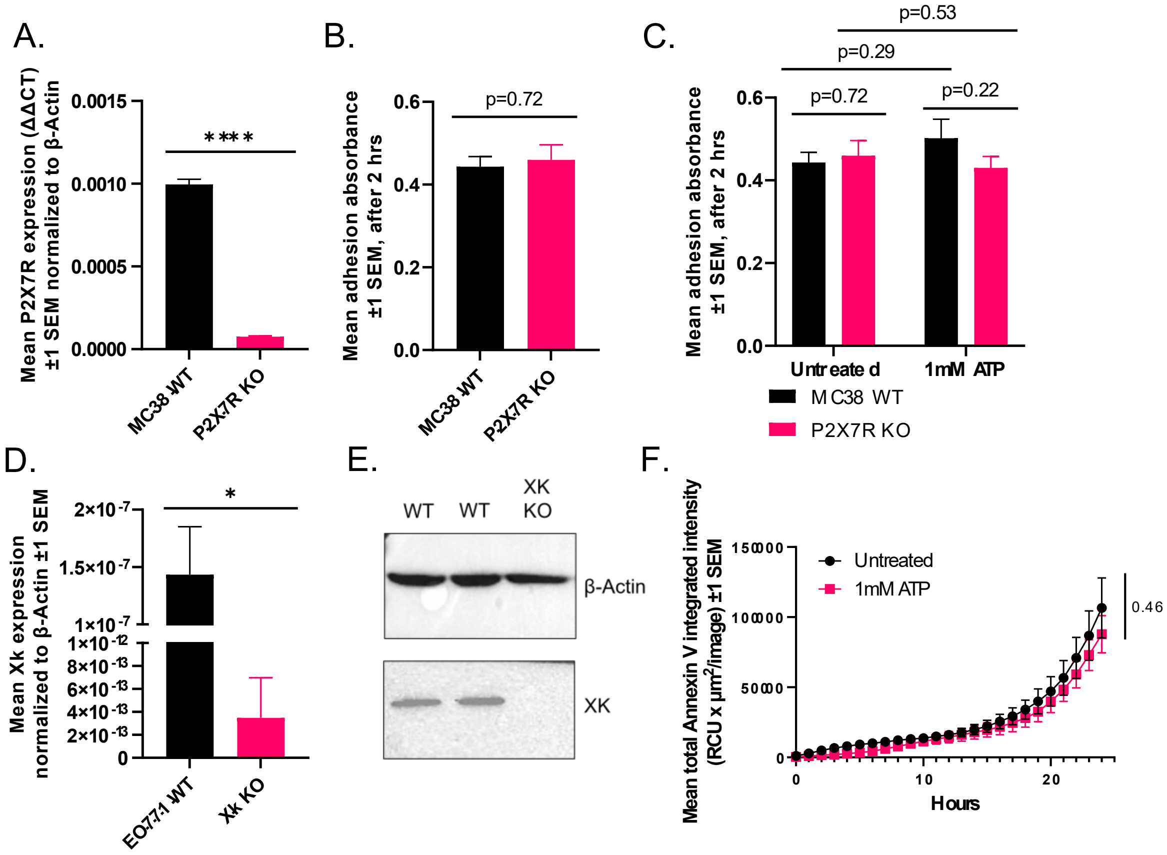


**Supplemental Figure 4. Knockout and validation of P2X7R from MC38 cells and Xk from EO771 cells.**

P2X7R knockout in MC38 cells was validated using qPCR (independent-samples t-test, $p<0.0001$, two-tailed, $n=3$) (A). An adhesion assay was run on the MC38 WT and P2X7R KO cells, both left untreated for 2 hours (independent-samples t-test, $p=0.14$, two-tailed, $n=5$) (B) and treated with 1mM ATP for 2 hours (independent-samples t-test, $p=0.29$ (MC38 WT), $p=0.53$ (P2X7R KO), $p=0.22$ (WT v KO treated) two-tailed, $n=5$) (C). Xk was knocked out of EO771 cells using CRISPR-Cas9, and the knockout was validated with qPCR (independent-samples t-test, $p<0.05$, two-tailed, $n=6$) (D) and western blot (E). Xk KO EO771 cells were either left untreated or treated with 1mM ATP. Both were stained with Annexin V, and Incucyte was used to assess PS externalization every hour for 24 hours (independent-samples t-test, $p=0.46$, two-tailed, $n=3$) (F). Data points reflect mean ±1 SEM. *=$p<0.05$, **=$p<0.01$, ***=$p<0.001$, ****=$p<0.0001$.

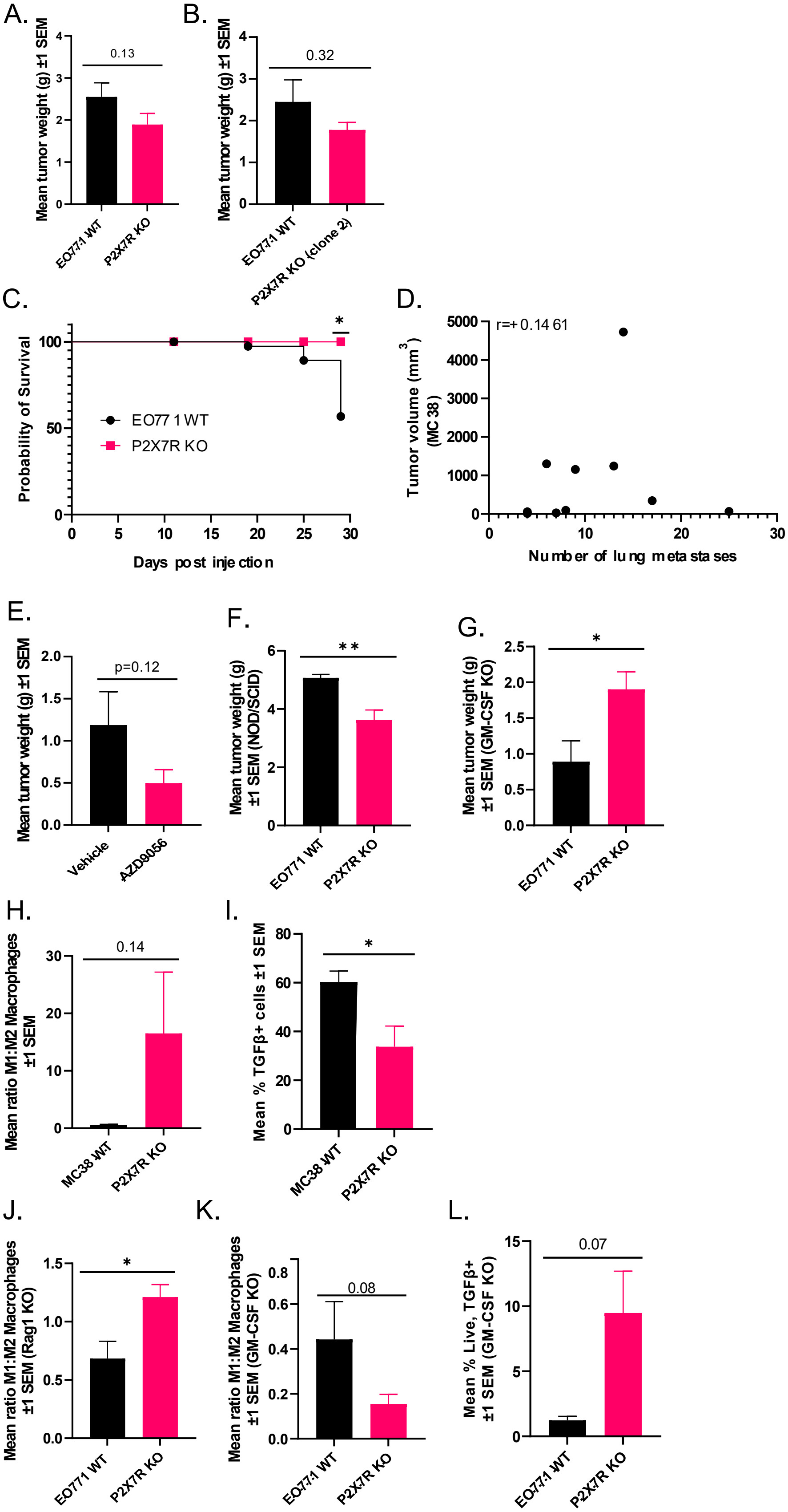

A.
Mean tumor weight (g) ±1 SEM
4
3
2
1
0
0.13
EO771 WT
P2X7R KO

B.
Mean tumor weight (g) ±1 SEM
4
3
2
1
0
0.32
EO771 WT
P2X7R KO (clone 2)

C.
Probability of Survival
100
50
0
*
EO771 WT
P2X7R KO
0 5 10 15 20 25 30
Days post injection

D.
Tumor volume ($mm^3$) (MC38)
5000
4000
3000
2000
1000
0
r=+0.1461
0 10 20 30
Number of lung metastases

E.
Mean tumor weight (g) ±1 SEM
2.0
1.5
1.0
0.5
0.0
p=0.12
Vehicle
AZD9056

F.
Mean tumor weight (g) ±1 SEM (NOD/SCID)
6
4
2
0
**
EO771 WT
P2X7R KO

G.
Mean tumor weight (g) ±1 SEM (GM-CSF KO)
2.5
2.0
1.5
1.0
0.5
0.0
*
EO771 WT
P2X7R KO

H.
Mean ratio M1:M2 Macrophages ±1 SEM
30
20
10
0
0.14
MC38 WT
P2X7R KO

I.
Mean % TGFβ+ cells ±1 SEM
80
60
40
20
0
*
MC38 WT
P2X7R KO

J.
Mean ratio M1:M2 Macrophages ±1 SEM (Rag1 KO)
1.5
1.0
0.5
0.0
*
EO771 WT
P2X7R KO

K.
Mean ratio M1:M2 Macrophages ±1 SEM (GM-CSF KO)
0.8
0.6
0.4
0.2
0.0
0.08
EO771 WT
P2X7R KO

L.
Mean % Live, TGFβ+ ±1 SEM (GM-CSF KO)
15
10
5
0
0.07
EO771 WT
P2X7R KO

**Supplemental Figure 5. P2X7R knockout results in lighter tumors, improved survival, less metastasis, and inflammatory immune polarization.**

EO771 WT or P2X7R KO tumors were implanted into the mammary fat pad of female C57BL/6J mice. On day 29, tumors were extracted and weighed (independent-samples t-test, $p=0.13$ (A), $p=0.32$ (B), two-tailed, $n=12$ (WT), $n=13$ (P2X7R KO)) (A,B). The probability of survival for mice with each tumor type was calculated with a Kaplan-Meier curve (Kaplan Meier, $p<0.05$, $n=12$ (WT), $n=13$ (P2X7R KO)) (C). MC38 tumor volumes were plotted against the lung metastases count at endpoint (Pearson’s correlation coefficient, Pearson’s $r=+0.1461$, $df=8$, $p=0.69$, $n=10$) (D). Tumors treated with vehicle or AZD9056 were extracted and weighed at endpoint (independent-samples t-test, $p=0.12$, two-tailed, $n=4$ (vehicle), $n=6$ (inhibitor)) (E). EO771 WT or P2X7R KO tumors were implanted into the mammary fat pad of female NOD/SCID ($n=5$) (F) or GM-CSF KO ($n=5$ (WT), $n=6$ (P2X7R KO) (G) mice. At endpoint, tumors were removed and weighed (independent-samples t-test, $p<0.01$ (F), $p<0.05$ (G), two-tailed) (F,G). The ratio of M1-like to M2-like macrophages was calculated for MC38 WT and P2X7R KO tumors based on flow cytometry data (independent-samples t-test, $p=0.14$, two-tailed, $n=4$ (WT), $n=3$ (P2X7R KO)) (H). The percentage of live, TGFβ-positive cells was quantified in MC38 WT and P2X7R KO tumors (two-sample Wilcoxon Test, $p<0.05$, $n=4$ (WT), $n=3$ (P2X7R KO)) (I). The ratio of M1-like to M2-like macrophages was calculated for each tumor type in the Rag1 KO mice bearing tumors ($n=6$) (J) and the GM-CSF KO ($n=4$ (WT), $n=6$ (P2X7R KO) (K) mouse model (independent-samples t-test, $p<0.05$ (J), $p=0.08$ (K), two-tailed). The percentage of live, TGFβ-positive cells was identified within EO771 WT and P2X7R KO tumors in the GM-CSF KO model (independent-samples t-test, $p=0.07$, two-tailed, $n=4$ (WT), $n=6$ (P2X7R KO)) (L). Data points reflect mean $\pm 1$ SEM. *=$p<0.05$, **=$p<0.01$, ***=$p<0.001$, ****=$p<0.0001$.

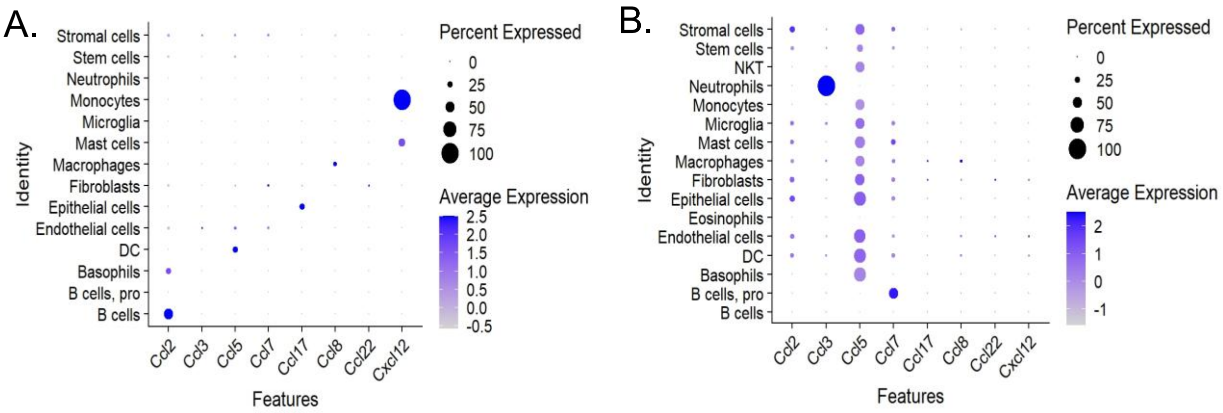


**Supplemental Figure 6.**

Dot plots were generated showing expression of macrophage-attracting chemokines per cell type in EO771 WT (A) and P2X7R KO (B) tumors (n=1 tumor per genotype).
